# Optimizing Double Network Hydrogels for Tensile Expansion Microscopy and Cell Culture

**DOI:** 10.64898/2026.12.21.775875

**Authors:** Marouen Zammali, Vignesh Venkataramani, Ramita Arampongpun, Danielle R. Latham, Tejasvin Shrikanth, Jason A. Guerrero, Ethan A. Older, Laura M. Sanchez, Lydia Kisley

**Affiliations:** Department of Physics, Case Western Reserve University, Cleveland, USA; Department of Chemistry, Case Western Reserve University, Cleveland, USA; Department of Chemistry and Biochemistry, University of California Santa Cruz, California, USA

**Keywords:** Tensile Expansion Microscopy, Tensile Expansion Mass Spectrometry, Double-network hydrogels, Hydrogel toughness, Multiaxial expansion, Alginate-polyacrylamide, Biological imaging, Mechanically driven magnification

## Abstract

Tensile Expansion Microscopy (TExM) and Tensile Expansion Mass Spectrometry (TExMS) mechanically magnify biological specimens for super-resolution optical imaging and single-cell molecular imaging, respectively, and are compatible with fixed and living samples. Both techniques rely on hydrogel substrates that combine high toughness, reproducible fabrication, and mechanical stability under biological and imaging conditions. Biocompatible alginate-Ca^2+^/polyacrylamide double-network hydrogels are engineered and characterized as functional substrates by controlling network composition, Ca^2+^ crosslinking, initiator concentration, and mold oxygen permeability. Optimized ammonium persulfate and N,N,N′,N′-tetramethylethylenediamine concentrations and low-oxygen-permeability molds enable fabrication under ambient conditions without precursor purging or inert-atmosphere processing. Mechanical screening identifies tensile toughness as a more informative selection criterion than Young’s modulus alone, capturing the balance between reinforcement and extensibility. The optimized formulation achieves a tensile toughness of 2.19 ± 0.12 MJ m^-3^ and sustains 4.2× multiaxial linear expansion without macroscopic fracture. Exposure to water, lysogeny broth, and Dulbecco’s modified Eagle medium alters swelling, stiffness, and apparent network connectivity, yet hydrogels conditioned in culture media retain nonlinear dissipative behavior and 4.2× expansion capability. The optimized hydrogels support tensile fluorescence imaging of bacterial microcolonies and mammalian cells. These results establish practical fabrication, mechanical selection, and operating-environment criteria for robust tensile expansion technology.

## 1. Introduction

Fluorescence microscopy enables molecularly specific visualization of biological structures, but the resolution of conventional far-field microscopy is limited by diffraction. Optical super-resolution nanoscopy methods overcome this limitation through specialized illumination, fluorophore photoswitching, acquisition, or reconstruction strategies.^[1]^ Expansion microscopy (ExM) offers a complementary approach in which fixed biological specimens are physically enlarged before imaging, allowing nanoscale information to be accessed using conventional fluorescence microscopes.^[2,3]^ In the original ExM workflow, molecular labels were anchored to a swellable polymer network formed within the specimen, the biological material was mechanically homogenized through proteolytic digestion, and swelling in water produced approximately 4.5-fold linear expansion with an effective lateral resolution of approximately 70 nm.^[2]^ Subsequent ExM variants broadened the range of retained biomolecules, compatible specimens, and achievable magnifications through changes in anchoring chemistry, hydrogel composition, homogenization, and expansion strategy.^[3–7]^

Despite these advances, conventional osmotic ExM remains a method for preserved specimens. Most workflows require fixation, molecular anchoring or retention, polymerization within the sample, mechanical homogenization, and swelling before final imaging.^[2–7]^ These requirements prevent continuous imaging during expansion, only providing observations before and after magnification rather than direct control over the expansion process. Further, living, viable samples are not compatible with the osmotic ExM due to the covalent fixation and digestion that can remove analytes of interest, such as metabolites or nutrients, during rinsing steps.

Tensile Expansion Microscopy (TExM) was recently introduced as a mechanically-driven expansion microscopy in which a biological specimen is supported on a pre-formed hydrogel and magnified through externally applied deformation.^[8]^ A nine-arm electromechanical iris device with automated tracking software applies coordinated multiaxial stretching while maintaining focus of the hydrogel surface on a fluorescence microscope, enabling the same region to be monitored throughout expansion.^[9]^ TExM was demonstrated using fixed NIH 3T3 fibroblasts and adherent living HeLa cells, along with OVCAR8-RFP ovarian cancer cells in a Tensile Expansion Mass Spectrometry (TExMS) variation of the method,^[10]^ establishing the feasibility of improving spatial resolution in fixed samples while continuously imaging viable cells during controlled mechanical magnification.^[8]^

The hydrogel is an active, functional component of TExM rather than merely a passive support. Alginate-Ca^2+^/polyacrylamide (Alg-Ca^2+^/PAAm) double-network (DN) hydrogels combine a reversible ionically crosslinked Alg network with a covalently crosslinked PAAm network.^[11,12]^ During large deformations in TExM, disruption of Alg-Ca^2+^ junctions dissipate mechanical energy, while the PAAm network preserves long-range connectivity and limits catastrophic crack propagation. This cooperative architecture provides the extensibility required for mechanically driven expansion.^[11]^ Similar strategies combining physically and covalently crosslinked networks have been successfully employed to develop tough and highly stretchable hydrogels for mechanically demanding technological applications.^[13]^

However, high stretchability or high Young’s modulus alone do not guarantee successful TExM performance. The hydrogel is locally constrained to the iris device arms by gripping mechanism combined with multi-directional radial stretching, creating stress concentrations near the gripping regions.^[9]^ A suitable substrate must resist fracture during large multiaxial deformation while remaining sufficiently compliant for the iris device to reach the target expansion. The hydrogel must also deform uniformly and reproducibly so that expansion produces predictable physical magnification of the attached biological specimen. Recovery after unloading may additionally be important for repeated or cyclic expansion workflows.

Challenges in preparing a TExM substrate occur during polymerization and the biological conditions for cellular samples. Hydrogel preparation must produce completely gelled, geometrically uniform, and reproducible specimens using procedures accessible to biological laboratories. This is particularly relevant for PAAm-containing hydrogels because oxygen can inhibit free-radical polymerization (FRP), while oxygen transport through gas permeable mold materials can produce weak or incompletely polymerized interfacial regions.^[14]^ The substrate must also reach a stable mechanical state after Ca^2+^ crosslinking and retain its functionality during biological use.^[15]^ Exposure to aqueous buffers and culture media can alter the dimensions, calcium content, swelling state, and mechanical properties of ionically crosslinked Alg hydrogels.^[16]^.

These considerations define the principal engineering goals for a TExM hydrogel: reproducible and accessible fabrication, uniform specimen geometry, sufficient extensibility and toughness to withstand large multiaxial expansion, manageable resistance to device actuation, dimensional stability and recoverability, and retention of mechanical functionality after exposure to relevant biological environments. Because these requirements are interdependent and may impose opposing constraints, improving one characteristic can compromise another. Such competing material requirements are a broader challenge in the engineering of strong and tough hydrogels for functional technological systems.^[17]^ For example, increasing crosslinking may enhance stiffness and load-bearing capacity but reduce compliance and extensibility, whereas a softer network may be easier to expand but more susceptible to grip-induced damage, strain localization, or fracture. A suitable TExM substrate should therefore balance mechanical robustness, deformability, uniform expansion, fabrication reproducibility, and biological compatibility at the system level rather than maximize any single material property.

Here, we systematically engineer Alg-Ca^2+^/PAAm DN hydrogels to address the application-specific requirements of tensile expansion microscopy for biological cellular samples. Three formulations, designated DN-Soft, DN-Medium, and DN-Stiff, were developed to access distinct compositional and mechanical regimes. We investigate how polymerization conditions and mold material influence reproducible hydrogel formation under ambient conditions, how network composition and Ca^2+^ soaking time regulate mechanical performance, and how standard biological-media exposure for both eukaryote and prokaryote cell culture affects hydrogel swelling and functionality. Together, this work establishes practical fabrication and material-design principles for mechanically reliable TExM substrates.

## 2. Results and Discussion

### 2.1. Hydrogel chemistry

The synthesis of Alg-Ca^2+^/PAAm DN-Soft, DN-Medium and DN-Stiff hydrogels follows a two-step method, as illustrated in Figure 1 and fully described in the Experimental section. Briefly, Alg and AAm were mixed in a glass container with a total polymer concentration of 10.56 wt.%, 12.42 wt.% and 23.36 wt.% for DN-Soft, DN-Medium and DN-Stiff, respectively. MBA and APS were added to the mixture and stirred to ensure homogenization (Figure 1a, i). TEMED was then introduced to start FRP (Figure 1a, ii) and the homogeneous precursor solution was poured into a silicone mold, sealed, and cured to form the PAAm covalently crosslinked network (Figure 1a, iii). The resulting hydrogels were then rested overnight to complete the formation of a stable network (Figure 1a, iv). Finally, the hydrogels were immersed in a 20 mM CaSO_4_ slurry for 15, 12, and 10 minutes for DN-Soft, DN-Medium, and DN-Stiff, respectively. This step allowed Ca^2+^ ions to diffuse into the hydrogels and ionically crosslink Alg chains through egg-box-type coordination (Figure 1a,v), thereby forming the final Alg-Ca^2+^/PAAm DN hydrogel.^[11,18]^ The influence of network composition including Ca^2+^ soaking time on the mechanical and rheological behavior of Alg-Ca^2+^/PAAm DN will be discussed later in the paper.

**Figure 1.**
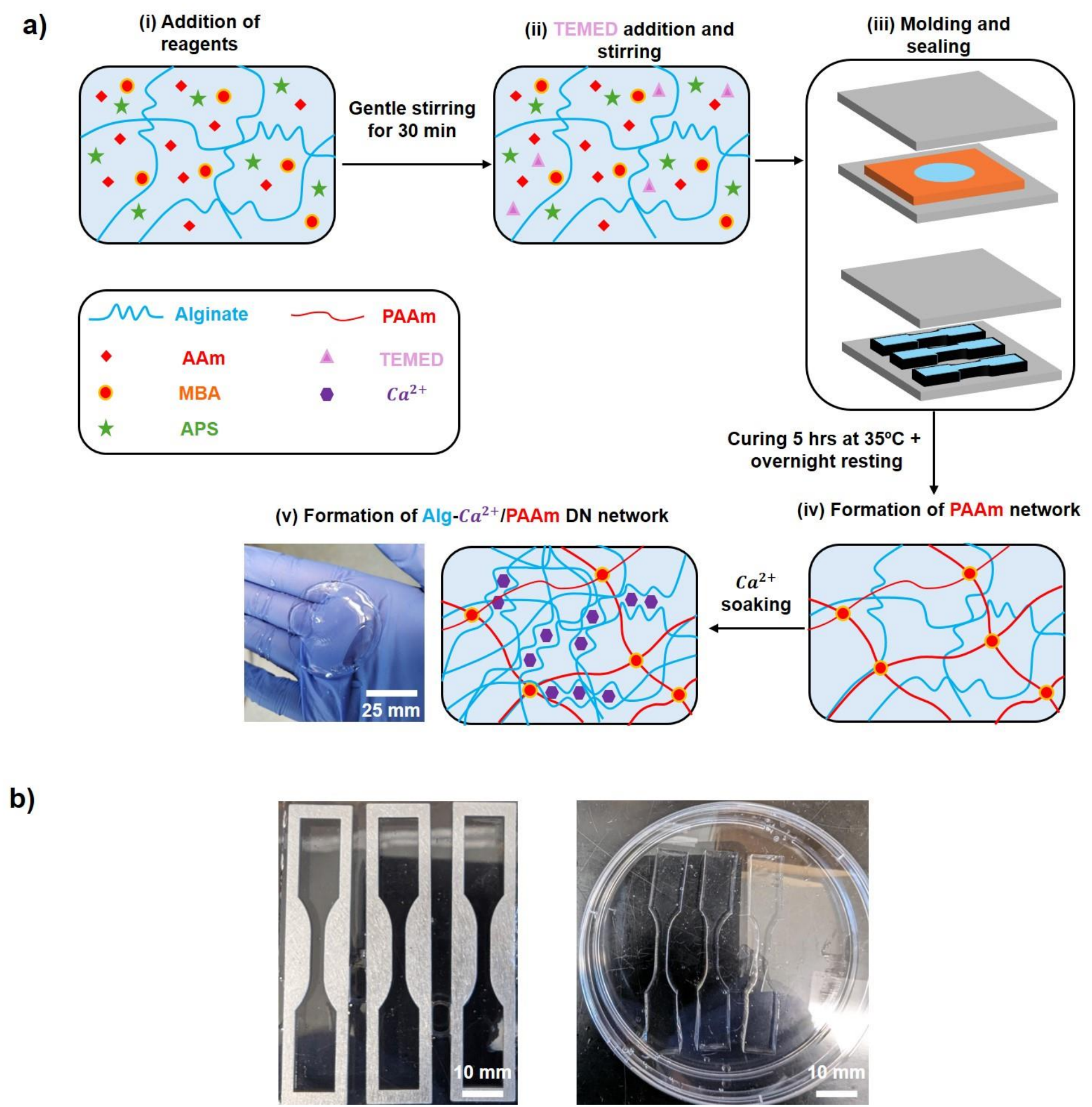
a) Schematic illustration of two-step Alg-Ca^2+^/PAAm DN hydrogel synthesis. The reagents, except TEMED, were first combined and gently mixed for 30 min. TEMED was then added, followed by gentle mixing and casting of the precursor solution into a sealed mold (disk [top] or dumbbell-shaped [bottom] molds). Thermal curing at 35 °C for 5 hours produced the covalently crosslinked PAAm network, and the samples were rested overnight. Subsequent soaking in an aqueous Ca^2+^ solution ionically crosslinked the Alg chains, yielding the final Alg-Ca^2+^/PAAm DN hydrogel. b) Photographs of CNC-machined anodized aluminum dog-bone molds and the resulting fully formed Alg /PAAm DN hydrogel specimens. The rigid, oxygen-impermeable molds were used in a sealed molding assembly to limit oxygen exposure during polymerization and prevent incomplete gelation.

### 2.2. Initiator stoichiometry and mold material enable reproducible hydrogel formation under ambient conditions

Suppressing oxygen inhibition is required to achieve the Alg-Ca^2+^/PAAm DN hydrogel polymerization. In FRP initiated by the APS/TEMED redox pair, molecular oxygen reacts with primary and propagating radicals to form comparatively unreactive peroxy radicals, thereby suppressing chain propagation and delaying or preventing PAAm network formation.^[19]^ Oxygen exclusion has also been employed in controlled radical polymerization systems, including atom transfer radical polymerization.^[20]^ This effect is particularly relevant for aqueous AAm formulations processed under ambient conditions because oxygen may be present both as dissolved gas in the precursor solution and through continuous diffusion from the surrounding atmosphere or molding materials.

The strong influence of oxygen inhibition was demonstrated by argon purging. Identical precursor solutions containing 10.56 wt.% total AAm and Alg, 0.073 wt.% MBA, 0.32 wt.% APS, and 0.25 wt.% TEMED were prepared. Here, APS and TEMED concentrations correspond to the typical range reported in standard DN hydrogel formulations.^[11,21–23]^ The precursor purged with argon for 5 minutes gelled within approximately 7 minutes, whereas the non-purged precursor remained liquid after 15 hours at room temperature (Figure S1). Although oxygen inhibition was effectively reduced by argon purging, the reproducibility depended strongly on the time elapsed between purging, transfer, casting, and sealing. Vacuum degassing was not pursued because the high viscosity of the Alg-containing precursor promoted extensive foaming under reduced pressure and introduced risks of water evaporation and changes in precursor composition. Further details regarding the evaluation of precursor-degassing strategies are provided in Supporting Note S1.

Glovebox and glove bags reduce oxygen quenching by providing inert conditions during polymerization, with the latter being used in osmotic ExM .^[24,25]^ APS and TEMED concentrations were screened to extend the gelation time sufficiently for argon purging, precursor transfer, repeated atmosphere-exchange cycles, casting, mold sealing, and transfer to the curing oven. A formulation containing 0.15 wt.% APS and 0.15 wt.% TEMED, combined with 90 seconds of argon bubbling, provided approximately 40 min of handling time and produced complete PAAm hydrogels when cast under inert conditions. In contrast, the corresponding non-purged precursor showed incomplete gelation, particularly in the narrow gauge region of the dog-bone specimens (Figure S2). The full formulation matrix and gelation outcomes are presented in Table S1 and Supporting Note S1.

Although glovebox and glove bag processing effectively controlled oxygen exposure, these approaches are poorly suited to the intended users of TExM due to challenges in access, time, and handling of samples. The TExM method is primarily designed for biological laboratories seeking to prepare expandable hydrogel substrates for cell imaging. Requiring an inert-atmosphere system would introduce specialized infrastructure that is not routinely available in many cell-biology laboratories, together with additional costs, training requirements, purging steps, and substantially longer preparation times. Moreover, conventional biological workflows are generally organized around sterile biosafety cabinets, humidified CO_2_ incubators, and controlled aerobic culture conditions rather than oxygen-free handling environments. Integrating hydrogel fabrication into a glovebox or glove bag would therefore complicate the transition between material preparation, surface functionalization, cell seeding, and culture. Further, work in gloveboxes or glove bags is cumbersome with the large gloves, leading to risks for sample damage. For a technology intended to be broadly adopted by biologists, eliminating the need for inert-atmosphere processing was consequently an important practical design requirement.

We therefore increased the APS and TEMED concentrations to compensate for oxygen-mediated radical consumption under ambient conditions. Increasing APS to 0.58 wt.% and TEMED to 0.61 wt.% enabled complete PAAm network formation without argon purging, despite continued oxygen exposure (Figure S3).

Mold material is a critical parameter to restrict atmospheric oxygen access to the hydrogel during polymerization. Silicone molds produced liquid-like residues and incompletely polymerized regions near the mold/hydrogel interface, consistent with the high oxygen permeability of silicone-based materials and previous reports of sparse or weakly crosslinked PAAm surface layers formed against oxygen-permeable molds.^[14]^ The mechanical consequences of oxygen-mediated incomplete polymerization have also been demonstrated in additive manufacturing, highlighting the importance of controlling oxygen exposure to ensure reproducible material properties.^[26]^ This consideration is also relevant to previously reported polymerization assemblies in which silicone molds were sealed using Parafilm.^[27]^ Although Parafilm can reduce evaporation and provide a physical cover, it is not an oxygen-impermeable barrier and therefore does not establish a rigorously oxygen-free polymerization chamber. Consequently, successful polymerization in a silicone-parafilm assembly should not be interpreted as evidence that oxygen inhibition is absent. Instead, polymerization may occur despite continued oxygen ingress because of differences in initiator concentration, monomer chemistry, sample geometry, or precursor volume. These factors should be explicitly considered when evaluating the reproducibility and uniformity of hydrogels produced using oxygen-permeable molding components.

Aluminium molds can reduce oxygen permeability near mold boundaries for narrow samples. Consistent with considerations of FRP and competing quenching, incomplete gelation persisted near the silicone interfaces in our system even after increasing the APS/TEMED concentrations (Figure S4). As an alternative, silicone molds can be replaced with CNC-machined aluminum molds sealed between two glass plates. This low-oxygen-permeability molding assembly produced fully formed dog-bone shaped specimens with uniform geometry and complete gelation throughout the narrow-gauge region (Figure 1b). Overall, the combination of optimized APS/TEMED stoichiometry and a sealed aluminum–glass molding assembly enabled straightforward and reliable Alg-Ca^2+^/PAAm hydrogel fabrication under ambient conditions, without precursor purging, glovebox processing, or other specialized inert-atmosphere procedures.

### 2.3. Mechanical and rheological testing optimizes double network toughness for tensile ExM via network composition and calcium immersion time

Tensile toughness is an important performance metric for TExM which must be balanced with considerations of hydrogel stiffness, extensibility, and energy dissipation and can be controlled with the polymer-network formulation including the extent of Ca^2+^-mediated Alg crosslinking. Figure 2a exhibits representative stress-engineering strain curves for the DN-Medium formulation after different soaking times in 20 mM CaSO_4_ and illustrates the extraction of the principal tensile parameters. Young’s modulus, *E*, was determined from the initial approximately linear region of the stress-strain response and represents the resistance of the hydrogel to small tensile deformation. The stress at failure, *σ_f_* and engineering strain at failure, *ε_f_* were measured immediately before the abrupt stress decrease associated with specimen rupture. The tensile toughness, *U_T_* was determined from the area under the stress-engineering strain curve up to failure: 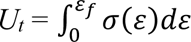

**Figure 2.**
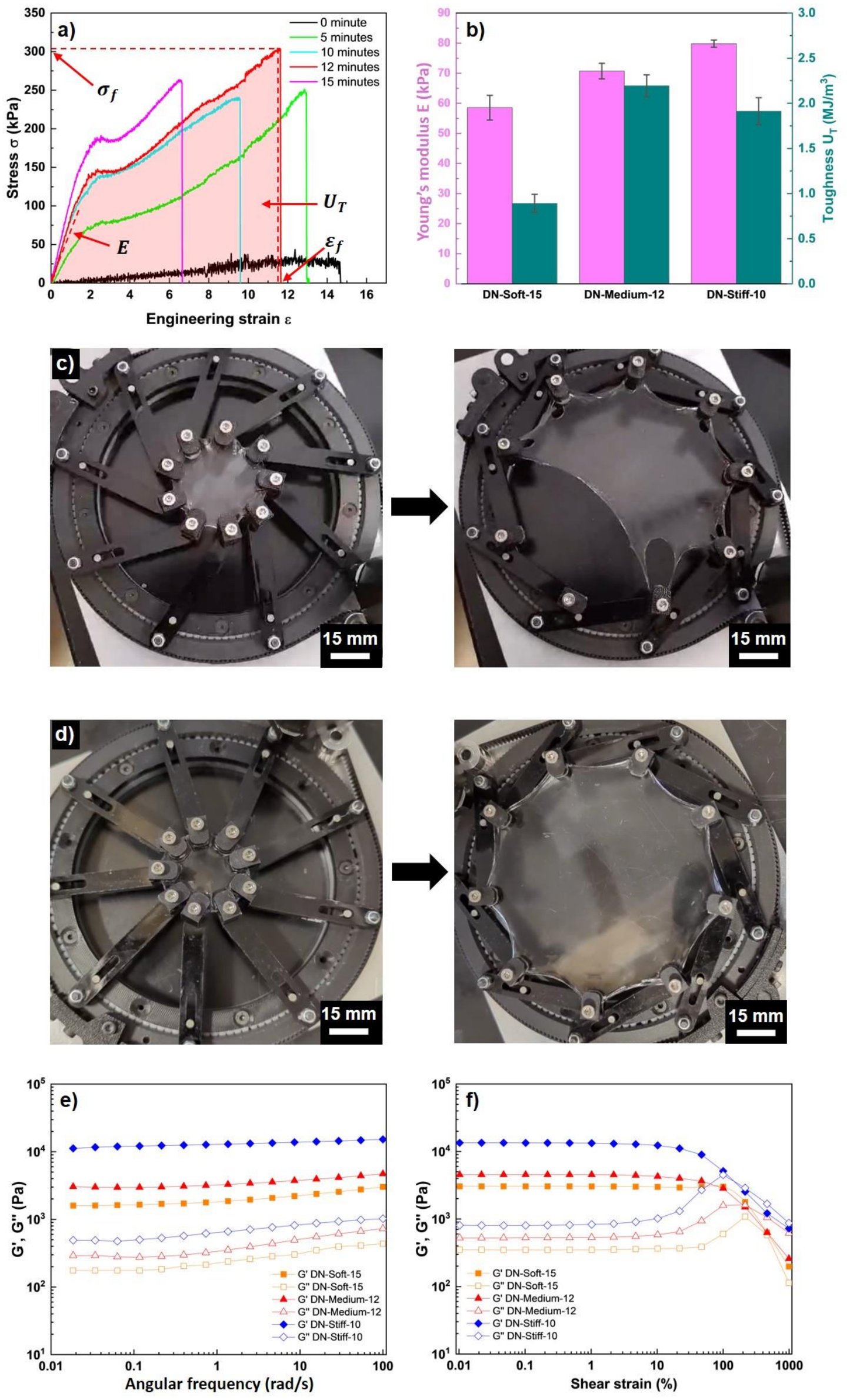
Tensile and rheological characterization of Alg-Ca^2+^/PAAm DN hydrogel formulations: a) Representative tensile stress–engineering strain curves of DN-Medium at different soaking times in calcium slurry, illustrating the extraction of Young’s modulus *E*, failure stress *σ_f_*, strain at failure *ε_f_*, and tensile toughness *U_T_*. b) Young’s modulus and tensile toughness of the expansion-optimized DN-Soft, DN-Medium, and DN-Stiff formulations. Error bars represent standard deviation, as each sample was tested in triplicate. c) Multiaxial expansion of a DN-Medium hydrogel without Ca^2+^ crosslinking, showing failure during deformation. d) Multiaxial expansion of the optimized DN-Medium-12 hydrogel, which sustained substantial deformation without visible macroscopic failure. Scale bars: 15 mm. e) Frequency sweeps showing G′ and G′′ within the linear viscoelastic regime. f) Strain-amplitude sweeps showing the transition into the nonlinear regime.

Mechanical testing requires equilibration of ionic crosslinking. Because ionic crosslinking was induced by external immersion in the CaSO_4_ slurry, the interval between removal from the slurry and mechanical testing was standardized. Preliminary measurements showed that the tensile response continued to evolve during the first 30 minutes after Ca^2+^ soaking but became essentially unchanged after 60 minutes (Figure S5, Note S2). All specimens were therefore equilibrated for 90 minutes under humidified conditions before tensile testing, ensuring that measurements were performed within the mechanically stabilized regime. Although post-crosslinking conditioning has previously been used for Ca^2+^-crosslinked Alg hydrogels,^[28]^ the waiting time between removal from the calcium slurry and tensile testing has rarely been isolated as an independent experimental parameter. This consideration is particularly relevant because calcium-mediated Alg gelation evolves spatially and temporally.^[15]^

The ionically crosslinked Alg network evolves with Ca^2+^-soaking time requiring an optimization of network reinforcement and extensibility. In the absence of Ca^2+^ soaking, the hydrogel reached a large strain of *ε_f_* = 14.6 ± 0.5 but sustained only a relatively low tensile stress (Figure 2a, black), consistent with the PAAm network acting as the principal load-bearing structure in the absence of a developed sacrificial Alg network. The Ca^2+^ soaking step markedly increased the initial slope and stress-bearing capacity through the formation of Alg-Ca^2+^ “egg-box” junctions between Ca^2+^ and guluronic acid (G) blocks of Alg. For example, for 12 minutes of soaking in Ca^2+^ slurry, we found that *E* = 71 ± 3 kPa and *ε_f_* = 11.6 ± 0.8 together with a large area under the stress-strain curve (Figure 2a, red). However, at longer Ca^2+^-soaking times, the increased modulus was accompanied by a substantial reduction in failure strain, consistent with more extensive ionic crosslinking restricting large-deformation compliance. This is demonstrated through the sample soaked for 15 minutes in Ca^2+^, where *E* = 81.4 ± 1.5 kPa and *ε_f_* = 6.6 ± 0.6 (Figure 2a, magenta). To this end, the resulting toughness depends on the balance between network reinforcement and extensibility, rather than on either Young’s modulus or failure stress alone. A longer Ca^2+^ soaking time could exhibit a large initial modulus but fail at a lower stretch, whereas a more balanced condition could absorb a larger amount of mechanical energy before rupture. Complete stress–engineering strain data for DN-Soft, DN-Medium, and DN-Stiff at all investigated Ca^2+^-soaking times are provided in Figure S6, Table S2 and Note S3.

Tensile toughness, not Young’s modulus, identifies the best performing hydrogels for TExM. Young’s modulus is commonly emphasized in cell–hydrogel studies because substrate stiffness influences cell spreading, traction forces, and migration.^[29]^. Yet, in the present work, the hydrogels must remain intact during large multiaxial deformation rather than merely provide a mechanically defined surface for cell adhesion. Accordingly, tensile toughness *U_T_* was considered the primary criterion for selecting the optimal Ca^2+^-soaking condition from each formulation. Figure 2b compares the selected optimal among DN-Soft, DN-Medium, and DN-Stiff conditions based on the highest toughness. The Young’s moduli increased from approximately 59 ± 4 kPa for DN-Soft-15 to 71 ± 3 kPa for DN-Medium-12 and 79.8 ± 1.2 kPa for DN-Stiff-10, confirming that the three formulations provide distinct stiffness regimes. In contrast, *U_T_* followed a nonmonotonic evolution: DN-Soft-15 exhibited a toughness of approximately 0.9 ± 0.1 MJm^−3^, DN-Medium-12 reached the highest value of approximately 2.19 ± 0.12 MJm^−3^, and DN-Stiff-10 retained a high toughness of approximately 1.91 ± 0.15 MJm^−3^. Thus, although DN-Stiff displayed the highest initial resistance to deformation, DN-Medium absorbed the largest total amount of energy before rupture. This distinction demonstrates why stiffness alone could not be used to identify the most suitable DN hydrogel condition for expansion for TExM.

The importance of toughness arises directly from the loading configuration of the hydrogel into the nine-arm iris.^[8]^ During loading and fixation, the gripping configuration introduces local compressive stress concentrations near the gripping interfaces (Figure 2c, d).^[9]^ Subsequent radial displacement of each arm places these regions under tension while simultaneously imposing large multiaxial deformation on the bulk hydrogel. The resulting combination of compression, tension, and geometric stress concentration can initiate cracks near the grips even when the bulk material remains below its nominal failure stretch. Young’s modulus *E* describes only the initial resistance to deformation, whereas toughness incorporates both the stress sustained by the hydrogel and the deformation accommodated before failure. Because toughness incorporates both the sustained stress and the deformation accommodated before failure, it provides a more informative empirical screening metric for resistance to iris-induced damage than Young’s modulus alone.

Ca^2+^-mediated Alg crosslinking contributes to toughness at two complementary mechanical levels related to the gripping and expansion of TExM. First, at the gripping interfaces, the reversible Alg-Ca^2+^ junctions can act as sacrificial interactions whose strain-induced disruption dissipates mechanical energy and may delay crack initiation and propagation. Meanwhile, the covalently crosslinked PAAm network preserves long-range connectivity and prevents catastrophic disintegration of the whole hydrogel. Second, across the bulk hydrogel, the Alg-Ca^2+^ network may additionally help the material accommodate the complex multiaxial loading imposed by the nine-arm iris. Thus, the cooperative DN architecture appears important for resisting grip-associated damage while permitting large multiaxial deformation up to 4.2× expansion factor. The complementary roles of permanent covalent crosslinks and reversible physical interactions in promoting hydrogel deformability and mechanical durability have also been demonstrated in other mechanically functional hydrogel systems.^[30]^

It should be noted that stress concentrations caused by specimen geometry and gripping can promote premature failure or slippage during biaxial and multiaxial testing of highly stretchable materials. Optimized cruciform or filleted geometries with rounded corners and defined gauge regions can reduce grip-induced stresses and improve strain uniformity.^[31–34]^ Further optimization of the hydrogel mold and specimen geometry is beyond the scope of this study and will be addressed in future work.

Oscillatory rheology demonstrates that the selected hydrogels combine stable solid-like behavior at small deformation with the activation of dissipative processes upon entering the nonlinear regime, further supporting the tensile results. In the frequency sweeps shown in Fig. 2e, the storage modulus, G′, remained higher than the loss modulus, G′′, across the investigated angular frequency range among the three selected formulations. The predominance of G′, together with its comparatively weak frequency dependence, confirms that the optimized hydrogels behave as viscoelastic solids with persistent network connectivity over the experimental timescale.

The rheological strain-amplitude sweeps provide additional evidence for the role of the ionic crosslinking in the energy-dissipation mechanism underlying the hydrogel toughness (Fig. 2f). At low strain amplitudes, G′ remained approximately constant and greater than G′′, defining the linear viscoelastic regime (LVER) in which the network structure remained largely undisturbed. As the strain amplitude increased, G′ began to decrease, indicating the onset of nonlinear structural rearrangement. This transition was accompanied by an increase and overshoot in G′′ across the selected formulations. The G′′ overshoot should not be interpreted as a direct quantitative measurement of tensile toughness; rather, it represents a rheological signature of enhanced viscous dissipation at the onset of network yielding. Importantly, this G′′ overshoot was observed only after Ca^2+^ crosslinking and was absent in the corresponding hydrogel without Ca^2+^ soaking (Figure S7). The response is therefore consistent with strain-induced disruption and reorganization of Alg-Ca^2+^ junctions during nonlinear deformation. The strain-dependent decrease in G′ accompanied by a G″ overshoot resembles a Payne-like response, commonly associated with the progressive disruption of weak physical interactions and enhanced energy dissipation during nonlinear deformation.^[35,36]^ Recent investigations of hybrid Alg/PAAm DN hydrogels have identified contributions from both inter-network hydrogen bonding and ionic interactions to network yielding.^[37]^ In the present DN architecture, this behavior is consistent with progressive disruption of Alg-Ca^2+^ junctions, possible rearrangement of inter-network interactions, frictional motion of polymer chains, and redistribution of load toward the permanent PAAm network. The dissipative response in all three optimized formulations supports the tensile observation that these gels can absorb mechanical energy before macroscopic failure.

The connection between calcium-induced toughness and expansion performance is ultimately demonstrated directly by the expansion experiments in the TExM iris (Figure 2c, d). In the absence of Ca^2+^ soaking, DN-Medium lacks a sufficiently developed sacrificial Alg-Ca^2+^ network and fails during iris-mediated expansion as localized stresses near the grippers evolve into macroscopic cracks (Figure 2c). Whereas the hydrogel subjected to the optimized Ca^2+^-soaking condition maintains macroscopic structural continuity and expands to approximately 4.2× without visible macroscopic fracture (Figure 2d). Interestingly, DN-Stiff-0 sustained multiaxial expansion even without Ca^2+^ crosslinking, further supporting tensile toughness rather than a specific crosslinking mechanism as a material-selection criterion for TExM (Note S3, Figure S8). Together, these results support a structure–property–function relationship in which formulation and Ca^2+^ treatment tune the tensile response, and optimized toughness is associated with successful large multiaxial expansion.

## 3. Biological media alter DN-Medium hydrogel mechanics while preserving TExM performance

In contrast to conventional osmotic ExM, which requires fixation, molecular anchoring, and destructive homogenization and is therefore restricted to fixed, non-viable specimens, TExM applies external mechanical deformation to a preformed hydrogel substrate and relies on a biological sample that has become adhered to its surface, which, in the case of living adherent cells, occurs naturally during cell culture. This approach bypasses the digestion step required for osmotic expansion and enables the expansion and real-time imaging of living, unfixed specimens.^[8–10]^ TExM has previously been demonstrated using live HeLa cells cultured on hydrogel substrates, enabling real-time imaging of adherent cells during mechanical expansion.^[8,9]^ Fixed 3T3 fibroblasts were also expanded to demonstrate that the platform remains compatible with conventional fixed-cell workflows as osmotic ExM and can provide the physical magnification required for super-resolution imaging. More recently, TExMS extended tensile expansion beyond optical microscopy by expanding live OVCAR8-RFP ovarian cancer cells and coupling the expanded samples with mass spectrometry imaging analysis.^[10]^ Together, these applications establish tensile expansion as a versatile platform for live- and fixed-cell studies that can support both high-resolution imaging, mechanobiology, and complementary molecular-analysis methods. In this workflow, biological specimens are cultured on or immobilized directly in a preformed Alg-Ca^2+^/PAAm DN hydrogel, which serves simultaneously as the biological substrate and the mechanically expandable platform.

The culture conditions are dictated by the growth conditions needed to support a variety of biological specimens. OVCAR8-RFP cells are cultured on a fibronectin-functionalized hydrogel and subsequently incubated in Dulbecco’s modified Eagle medium (DMEM), whereas *Vibrio cholerae* is incubated on the hydrogel in 0.5× lysogeny broth (LB). DMEM is a defined media with 155 mM Na^+^, 5.3 mM K^+^, 1.8 mM Ca^2+^, and 0.8 mM Mg^2+^, along with bicarbonate, phosphate, amino acids, and glucose (25 mM), while the 0.5× LB complex medium contains 5 g/L tryptone, 2.5 g/L biologically-derived yeast extract, and 5 g/L NaCl (approximately 85 mM). As mentioned in the experimental section, the surface-functionalization treatments involve small volumes confined primarily to the hydrogel surface and did not produce appreciable macroscopic swelling. We therefore focused on the effects of the prolonged aqueous and culture-medium exposures most likely to influence the bulk hydrogel: DMEM and 0.5× LB. Acellular hydrogels were incubated for 24 h in DMEM or 0.5× LB to reproduce the biological-media conditions, while water-soaked hydrogels served as a low-ionic-strength reference for swelling in the absence of added culture-medium components.

Because successful TExM requires a predictable and uniform stretching factor, it is critical to evaluate whether these complex, multi-ion media environments alter the structural integrity of the hydrogel or mechanical performance prior to expansion and imaging. Oscillatory shear rheology was used to resolve changes in the low-strain elasticity and nonlinear dissipative response of the conditioned hydrogels. Uniaxial tensile testing of the media-conditioned hydrogels was attempted; however, pronounced swelling and extreme softness generated forces near the practical resolution of the load cell, resulting in noisy and poorly reproducible stress–strain curves. Post-conditioning toughness could therefore not be quantified reliably from these measurements. Therefore, we first examined the linear rheological response to determine whether aqueous conditioning altered the bulk mechanical state of the TExM substrate (Figure 3a).

**Figure 3.**
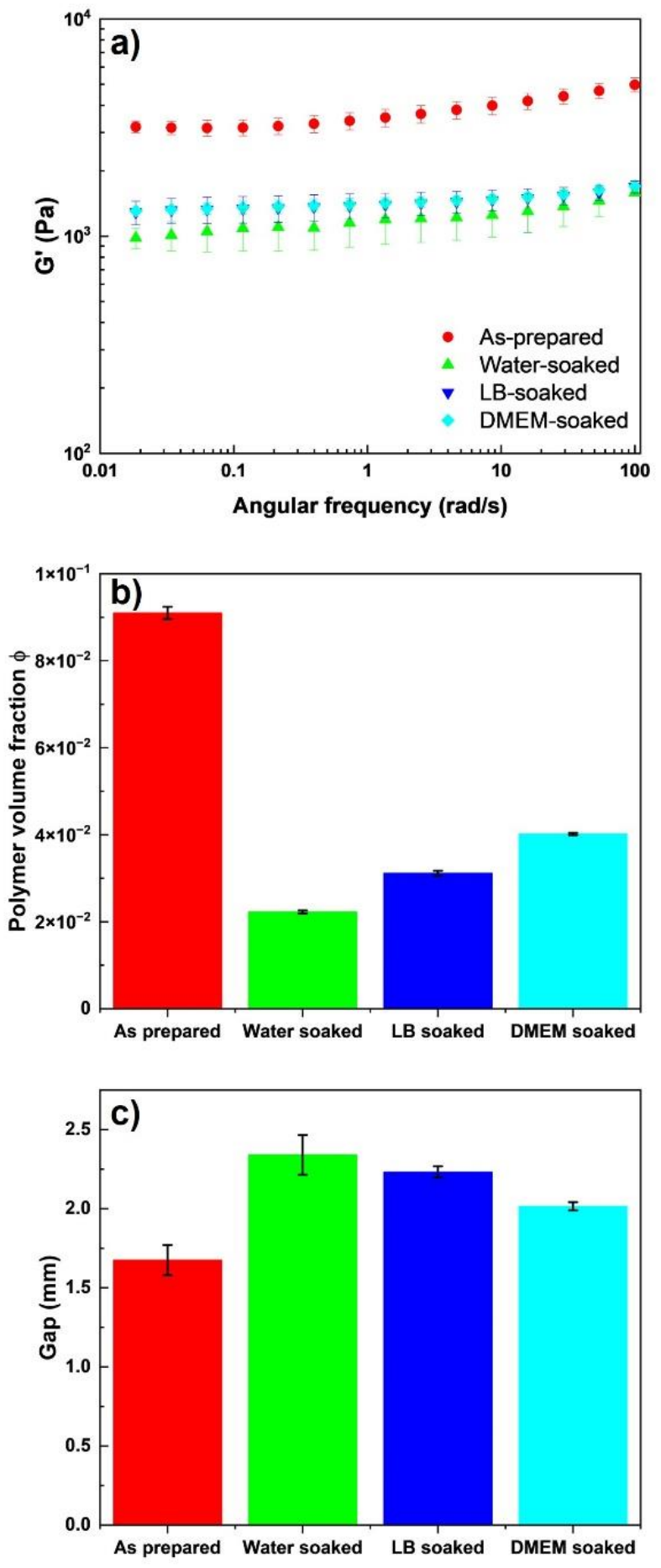
Biological media reshape the swelling state of Alg-Ca^2+^/PAAm DN hydrogels: a) Frequency sweeps of the storage modulus G’ for as-prepared hydrogels and hydrogels soaked for 24 h in different aqueous environments. b) Estimated polymer volume fraction, *φ*, for as-prepared and 24 h-soaked hydrogels. c) Sample thickness, estimated from the rheometer gap at a normal force of 0.25 N, for as-prepared and 24 h-soaked hydrogels. Data are presented as mean ± standard deviation from three independent hydrogel samples (n = 3).

DN hydrogels incubated with biological media retained a predominantly solid-like rheological response after incubation. Hydrogels soaked in water, DMEM, and 0.5× LB exhibited weakly frequency-dependent G′, with G′ exceeding G′′ over the measured frequency range. Nevertheless, immersion caused a clear reduction in stiffness relative to the as-prepared hydrogel. The plateau G′ decreased from approximately 3150 ± 200 Pa in the as-prepared state to 980 ± 100, 1288 ± 27, and 1300 ± 200 Pa after incubation in water, 0.5× LB, and DMEM, respectively (Figure 3a). Thus, all three aqueous environments softened the hydrogel, while the persistence of a nearly frequency-independent, predominantly elastic response indicated that a continuous load-bearing network remained present.

Swelling-induced network dilution contributes to hydrogel softening, while differences among the media may reflect the distinct ionic composition and effects on the reversible Alg-Ca^2+^ network. To explain the observed mechanical softening and understand the structural differences between the soaking conditions, the rheological data must be interpreted alongside the macroscopic swelling. The reduction in stiffness was interpreted together with changes in polymer volume fraction *φ* and sample thickness at 0.25 N normal force (Figure 3b,c). While the as-prepared hydrogel exhibits the highest polymer volume fraction *φ*_0_ = (9.10 ± 0.14) × 10^-2^ and the lowest gap thickness of 1.67 ± 0.09 mm, the water-soaked control sample undergoes the strongest osmotic swelling among the tested conditions, resulting in the lowest polymer volume fraction *φ_water_* = (2.22 ± 0.04) × 10^-2^ and the largest thickness of 2.34 ± 0.13 mm. The stronger swelling in water could be consistent with reduced ionic screening of Alg carboxylate groups, which increases electrostatic repulsion and the osmotic driving force for solvent uptake. Conversely, hydrogels incubated in 0.5× LB and DMEM exhibited less swelling, with *φ_LB_* = (3.12 ± 0.06) × 10^-2^ and *φ_DMEM_* = (4.02 ± 0.03) × 10^-2^, respectively. Their corresponding gap thicknesses were 2.23 ± 0.03 mm and 2.01 ± 0.02 mm. The reduced swelling in the culture media could be attributed, at least in part, to electrostatic screening of the charged Alg chains by dissolved monovalent ions (80-85 mM of Na^+^ in 0.5× LB and approximately 150 mM of Na^+^ in DMEM). Similar medium-dependent swelling behavior has been reported for alginate-based hydrogels, where swelling in DMEM was reduced relative to pure water due to electrostatic screening by dissolved ions.^[38]^ However, dissolved ions can influence the hydrogel structure through both electrostatic screening and modulation of the Alg-Ca^2+^ ionic junctions, potentially altering the swelling behavior and effective network connectivity. Together, these measurements show that the composition of the surrounding medium strongly influences both the swelling state and bulk stiffness of the hydrogel. However, the raw modulus alone does not reveal how much of the observed softening arises from physical network dilution rather than changes in ionic-network connectivity.

### 3.1. Apparent network connectivity is reduced in biological media

To quantitatively interpret the relationship between media-induced hydrogel swelling and the associated reduction in elastic modulus, we considered established scaling laws that relate the elasticity of swollen polymer networks to polymer volume fraction. In general, the elastic modulus G′ of a swollen network follows a concentration-dependent power law, G′ ∼ *φ^n^*, where the scaling exponent *n* depends on chain conformation, solvent quality, and network architecture. The classical Flory–Rehner framework treats the network strands as ideal Gaussian chains undergoing affine deformation and predicts a relatively weak dependence, *n* = 1/3.^[39,40]^ In contrast, de Gennes’ semidilute scaling theory accounts for excluded-volume interactions in a good solvent and predicts a much steeper dependence, *n* = 9/4.^[41–45]^ These models provide useful reference descriptions for homogeneous networks; however, variations in branching, strand-length distribution, and proximity to the gelation threshold can further modify the concentration dependence of network elasticity.^[45]^

We first applied the Flory–Rehner and de Gennes models to the water-swollen hydrogel, using water immersion as a reference condition expected to be dominated primarily by osmotic swelling. The corrected modulus was calculated according to the following equation:

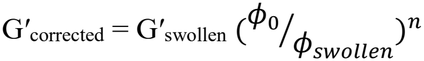

where *φ*_0_ and *φ_swollen_* are the polymer volume fractions of the as-prepared and swollen hydrogels, respectively, and *n* is the exponent associated with the selected scaling model. Neither model adequately reproduced the experimentally observed elastic response of the water-swollen hydrogel following normalization for polymer dilution (Figure S9 and Note S4).

The polyelectrolyte gel scaling framework developed by Rubinstein et al.^[46]^ accounts for electrostatic contributions associated with charged polymer networks, which are not explicitly accounted for in these classical models. This framework incorporates electrostatic interactions between fixed charges and mobile ions, making it particularly relevant to the present DN hydrogel system. In the salt-free regime, electrostatic repulsion stretches the charged chains, and the modulus is predicted to scale approximately as G′ ∼ *φ*^5/6^. Applying the polyelectrolyte scaling exponent produced close agreement between the corrected and as-prepared modulus profiles (Figure 4a). Within this normalization, the result is consistent with swelling-induced dilution and electrostatic effects being major contributors to the reduction in G′ observed after water immersion. This agreement does not exclude the possible concurrent Ca^2+^ redistribution or changes in reversible Alg-Ca^2+^ junctions.

**Figure 4.**
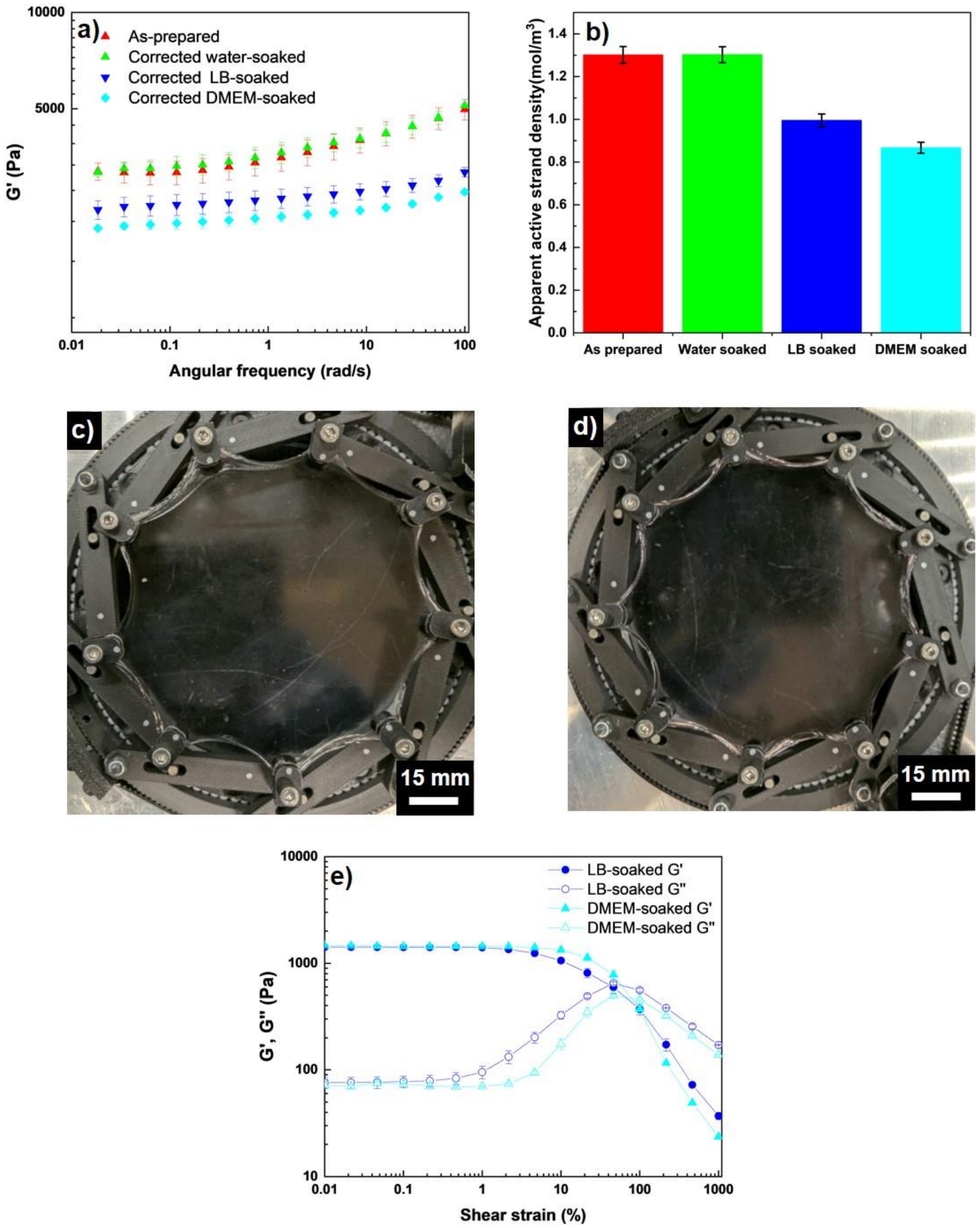
Semi-empirical scaling analysis reveals media-dependent changes in apparent network connectivity while nonlinear dissipative behavior is retained. a) Corrected G’ profiles of water, LB, and DMEM-soaked hydrogels compared with the as-prepared hydrogel using Rubinstein et al. scaling model. b) Apparent active strand density calculated from the corrected modulus values for as-prepared and soaked hydrogels. Data are presented as mean ± standard deviation from three independent hydrogel samples (n = 3), c) Multiaxial expansion of a DN-Medium-12 hydrogel after 24 h incubation in 0.5× LB media. d) Multiaxial expansion of a DN-Medium-12 hydrogel after 24 h incubation in DMEM. e) Amplitude sweeps of LB and DMEM-soaked hydrogels showing G′′ overshoot behavior, consistent with strain-induced dissipation by remaining reversible Alg-Ca^2+^ ionic junctions.

Having established water-soaked as the low-ionic-strength reference condition, we next considered the ionically rich environments represented by LB and DMEM. These ions screen the negatively charged COO⁻ groups of Alg, reduce electrostatic repulsion, and decrease solvent uptake relative to water. At the same time, monovalent ions such as Na⁺ and K⁺ may compete with Ca^2+^ at the ionic junctions, potentially weakening or reorganizing the Alg-Ca^2+^ network. DMEM also contains approximately 1.8 mM Ca^2+^, which may partially replenish Alg-Ca^2+^ junctions or alter the ion-exchange equilibrium. Its net contribution cannot be inferred from concentration alone within this multicomponent ionic environment. For the high-salt regime, the polyelectrolyte model predicts 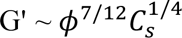, where *C*_s_ is the internal salt concentration. Because each hydrogel was equilibrated in a fixed external medium, the term 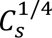 was treated as an approximately constant prefactor within each medium, and the volume-fraction dependence was normalized using *n* = 7/12. However, this approximation does not imply that the salt-dependent prefactor is identical across the different conditioning environments. Therefore, the magnitude of the inferred changes in apparent network connectivity remains dependent on the assumptions of the adopted scaling framework, including the selected scaling exponents, and should not be interpreted as a quantitative measure of ionic junction dissociation.

The polyelectrolyte-gel scaling framework nevertheless assumes that the network topology remains fixed during swelling, with the number of junctions and the average strand length treated as invariant. This assumption provides a useful reference for water-swollen hydrogels but is unlikely to remain strictly valid in LB or DMEM, where ion exchange, electrostatic screening, and Ca^2+^ redistribution may continuously alter the population of mechanically active Alg-Ca^2+^ junctions. The simple scaling frameworks considered here do not simultaneously account for an interpenetrating neutral PAAm network, a charged Alg network, and reversible ionic crosslinks undergoing reorganization in multicomponent biological media. The broader challenge of extending structure-property models to diverse hydrogel architectures has also been highlighted in recent work on swollen polymer networks.^[47]^

The polyelectrolyte scaling framework was therefore used as a semi-empirical reference normalization of the DN hydrogel elasticity that accounts for the presence of the charged Alg network, rather than as an exact constitutive model. In principle, a system-specific scaling exponent could be determined experimentally by measuring G′ over a sufficiently broad range of polymer volume fractions and extracting the slope of log G′ versus log *φ* under each relevant ionic condition. Such an analysis would require a dedicated experimental matrix and constitutes a separate polymer-physics investigation beyond the scope of the present work, which focuses primarily on the development and validation of the TExM platform.

### 3.2. TExM expansion remains robust despite media-induced reductions in apparent active strand density

Within these theoretical limitations, the normalized modulus was used as a comparative measure of the apparent network connectivity retained after exposure to each biological medium. Within the selected scaling normalization, the corrected LB and DMEM profiles remained below the as-prepared modulus, suggesting mechanical changes beyond simple polymer dilution (Figure 4a). The apparent elastic strand density proxy *ν* (an operational comparative metric derived from the corrected modulus using rubber-elasticity scaling rather than a direct measurement of molecular crosslink density) was estimated from the corrected modulus using rubber elasticity as follows:

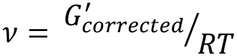

where *R* is the universal gas constant and *T* is the absolute temperature.

The apparent active strand density remained essentially unchanged after water immersion, with values of approximately 1.302 ± 0.039 mol.m^−3^ and 1.303 ± 0.037 mol.m^−3^ for both the as-prepared and water-soaked hydrogels, respectively (Figure 4b). Within the adopted scaling framework, the similar *ν* values are consistent with swelling-induced dilution accounting for most of the measured softening in water-soaked samples. In contrast, ν decreased to approximately 0.995 ± 0.030 mol.m^−3^ after incubation in 0.5× LB, corresponding to a 24% reduction in apparent mechanically effective strand density relative to the as-prepared state. A larger decrease was observed after DMEM incubation, for which ν reached approximately 0.867 ± 0.026 mol.m^−3^, corresponding to a 33% reduction in apparent mechanically effective strand density. The apparent active strand density in the DMEM-conditioned hydrogel was approximately 13% lower than that in the LB-conditioned hydrogel. These values should not be interpreted as direct counts of Alg-Ca^2+^ crosslinks; rather, they provide comparative estimates of the apparent network connectivity remaining after exposure to each medium. Notably, the inferred media-dependent changes in network connectivity are consistent with the findings of Harder et al., who reported a substantial decrease in Alg microgel elasticity upon exposure to sodium-rich, multicomponent culture media.^[48]^

The practical question for TExM, however, is whether this reduction in apparent network connectivity compromises the ability of the hydrogel to undergo large, multiaxial expansion. Despite the media-induced changes in G′ and apparent network connectivity, both conditioned hydrogels retained sufficient macroscopic mechanical integrity to undergo approximately 4.2× multiaxial expansion (Figure 4c and d). Because post-conditioning tensile toughness could not be quantified reliably, this result is interpreted as functional retention of large-deformation capability rather than direct evidence that tensile toughness was preserved.

The nonlinear rheological response of media-conditioned hydrogels provides insight into how the hydrogels remain expandable despite the reduced apparent network connectivity. The persistence of the Ca^2+^-dependent G′′ overshoot after LB and DMEM conditioning indicates that the conditioned networks retain a nonlinear dissipative contribution associated with reversible Alg-Ca^2+^ interactions (Figure 4e). Compared with the as-prepared hydrogel, both LB- and DMEM-conditioned samples exhibited broader G′′ overshoots, suggesting a more distributed yielding process and potentially greater structural heterogeneity after equilibration in biological media. The differences in the onset and breadth of the LB- and DMEM-conditioned G′′ overshoots indicate that the distribution of strain-activated dissipative processes depends on the conditioning medium. These differences are consistent with medium-dependent reorganization of the ionic network, although separating the contributions of electrostatic screening, Ca^2+^ exchange, and Ca^2+^ redistribution would require direct measurements of ion content or transport.

Together, these results show that biological media measurably modify the swelling state, stiffness, and apparent network connectivity of the Alg-Ca^2+^/PAAm substrate, while preserving the nonlinear energy-dissipation mechanisms and macroscopic extensibility required for TExM. Consequently, hydrogel performance should be evaluated after exposure to the relevant culture medium rather than inferred solely from the as-prepared material.

## 4. Optimized Alg-Ca^2+^/PAAm hydrogels enable tensile expansion imaging of diverse biological specimens

Having established that the optimized hydrogels retained their mechanical functionality after exposure to mammalian and bacterial culture media, we next evaluated whether this robustness translated into practical fluorescence imaging of biological specimens before and after tensile expansion.

The compatibility of the optimized hydrogel with bacterial samples was evaluated using fluorescent *Vibrio cholerae* microcolonies cultured on the substrate for 24 hours in 0.5× LB (Figure 5a and b). Representative fluorescence images acquired from different samples and imaging regions show that microcolonies appear more widely separated in the expanded state, consistent with deformation of the underlying hydrogel. Imaging was performed at a maximum expansion factor of approximately 2.5× due to limitations imposed by the combined expansion device and microscope configuration. Importantly, despite the changes in swelling state and mechanical properties induced by incubation in LB, the bacteria-bearing hydrogel retained its ability to withstand large multiaxial deformation while supporting fluorescence imaging of bacterial microcolonies, demonstrating its suitability for TExM under these culture conditions.

**Figure 5.**
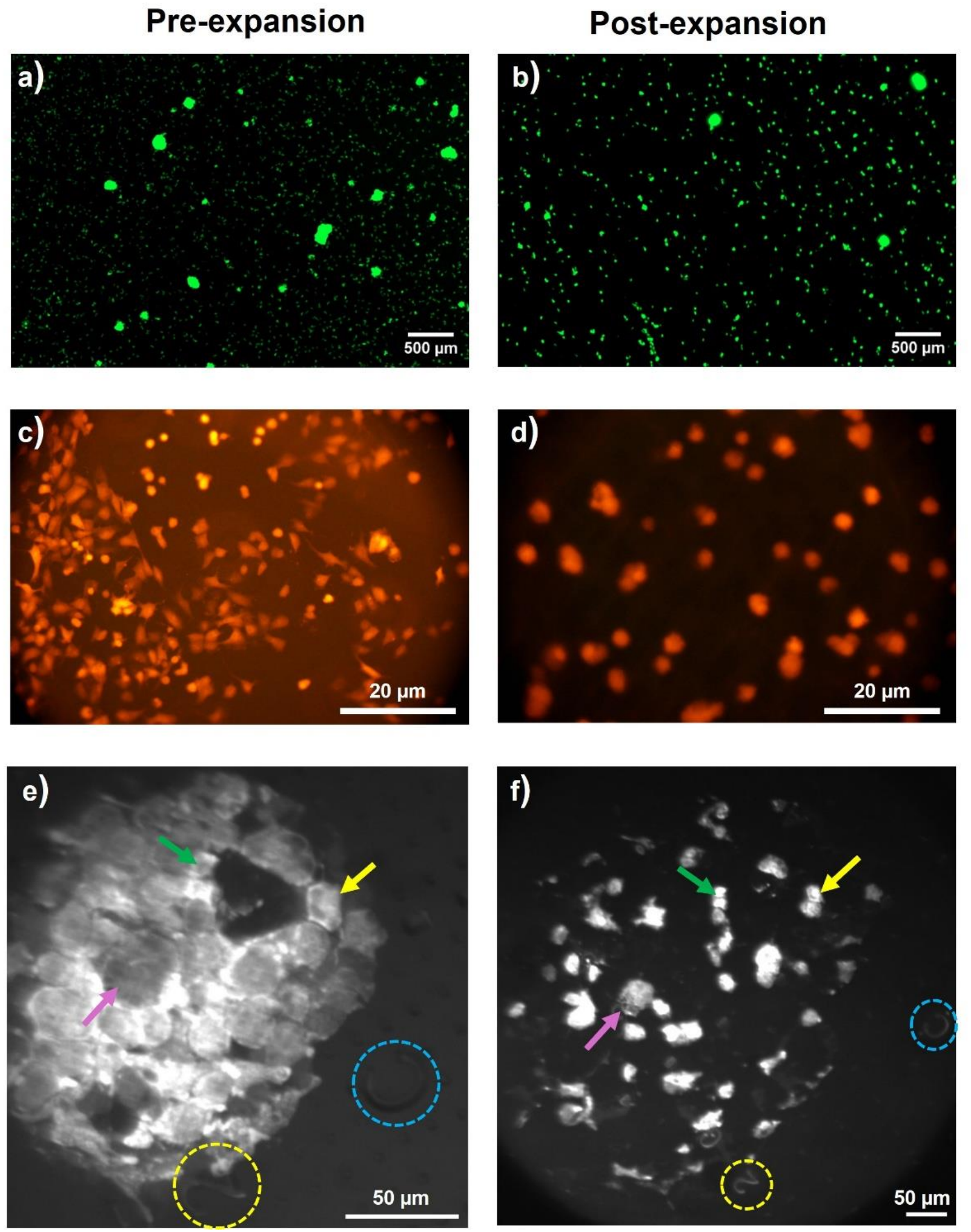
Optimized Alg-Ca^2+^/PAAm DN hydrogels support tensile fluorescence imaging of bacterial microcolonies and mammalian cells. a,b) Representative fluorescence images of GFP-expressing *Vibrio cholerae* microcolonies cultured for 24 hours on the hydrogel in 0.5× LB, before and after multiaxial tensile expansion, respectively. Scale bars: 500 µm. c,d) Representative fluorescence images of RFP-expressing OVCAR8-RFP cells cultured for 24 hours on sulfo-SANPAH- and fibronectin-functionalized hydrogels, before and after multiaxial tensile expansion, respectively. Scale bars: 20 µm. e, f) Representative fluorescence microscopy images of live HeLa cells expressing the genetically encoded tubulin-mClover3 reporter before (e, 1.2×) and after (f, 3.8×) tensile expansion of the DN hydrogel. The green, magenta, and yellow arrows identify three corresponding HeLa cells tracked before and after expansion, while the blue and yellow dashed circles highlight fiducial landmarks used to identify the same region of interest. Both images were acquired using 20X objective and independently cropped and resized for presentation to retain the corresponding cells and fiducial landmarks across the two expansion states. Scale bars: 50 µm.

RFP-expressing OVCAR8 cells were cultured for 24 h on DN hydrogels functionalized with sulfo-SANPAH and fibronectin and imaged using fluorescence microscopy (Figure 5c and d). Before expansion, the cells appeared as closely spaced fluorescent clusters across the hydrogel surface. Following multiaxial tensile expansion, the cells appeared more widely separated and exhibited larger apparent dimensions, together with a more rounded morphology. Although this morphological change may reflect a cellular response to the imposed mechanical deformation, the persistence of localized cytosolic RFP fluorescence suggests the absence of extensive cell lysis during expansion. Since TExM of living, unfixed specimens relies on cell-mediated adhesion to the substrate rather than molecular anchoring, the hydrogel must accommodate large multiaxial deformation while maintaining cell-substrate adhesion. These observations demonstrate that the optimized DN hydrogel combines the mechanical deformability and surface functionality required to support tensile expansion imaging of mammalian cells.

Beyond fluorescence microscopy, the fixation-free tensile-expansion workflow enabled by our DN-medium-12 hydrogel was also compatible with MALDI mass spectrometry imaging. Representative ion maps of taurine and glutathione showed more prominent and spatially localized metabolite-associated signals in samples processed using TExMS than in conventionally fixed samples (Figure S10). Because low-molecular-weight metabolites may be extracted or redistributed during fixation and washing, these observations support the potential of fixation-free tensile expansion to retain molecular information that may be diminished during conventional sample preparation. Beyond its mechanical function, the continuous, hydrated DN network may also influence the transport and spatial distribution of metabolites in the extracellular environment surrounding adherent cells. However, the extent to which the polymer network directly restricts metabolite diffusion or contributes to their retention remains to be established.

Furthermore, HeLa cells expressing the genetically encoded tubulin-mClover3 fluorescent reporter were monitored before and after tensile expansion (Figures 5e and f). Fluorescence imaging was performed using 488 nm excitation at approximately 4 mW laser power, with an exposure time of 150 ms per frame. To improve image quality, 20 consecutive frames were acquired and averaged. At 1.2× expansion, the HeLa cells formed a densely packed cluster with substantial cell–cell contact and poorly distinguishable individual boundaries. Following expansion of the hydrogel to 3.8×, the initially compact cluster exhibited pronounced spatial separation, allowing individual cells and their associated fluorescence signals to be more readily distinguished. The corresponding two-photon lithography fiducial landmarks,^[8]^ highlighted by dashed circles in both panels, enabled identification of the same region of interest before and after expansion, while the colored arrows (green, magenta, and yellow) identify three individual HeLa cells tracked between the two expansion states.

The increased intercellular spacing observed after expansion illustrates the ability of TExM to mechanically separate densely packed living cells while maintaining their optical traceability. Notably, the three identified HeLa cells remained distinguishable through the tubulin-mClover3 fluorescence following large substrate deformation, despite the substantial changes in their spatial arrangement relative to neighboring cells. These observations are consistent with the previously reported behavior of live HeLa cell clusters under tensile expansion, in which progressive substrate stretching promotes cell–cell separation and facilitates the visualization of individual cellular structures.^[8]^ Importantly, the results further demonstrate the functional role of the DN hydrogel as a mechanically extensible, cell-compatible substrate that enables controlled deformation and fluorescence imaging of living cellular samples without requiring chemical fixation or enzymatic digestion.

The mechanical robustness and high extensibility of the optimized Alg-Ca^2+^/PAAm DN hydrogel are particularly important for achieving super-resolution imaging through TExM, where the substrate must withstand substantial multiaxial deformation while supporting the physical magnification of cellular structures. The ability of the hydrogel to accommodate large deformation without macroscopic fracture enables the spatial separation of closely spaced fluorescent features that would otherwise remain indistinguishable under conventional fluorescence microscopy. To demonstrate this material functionality, fixed NIH 3T3 fibroblasts immunostained for α-tubulin were imaged using the same 100× oil-immersion objective before (1.0×) and after (4.0×) tensile expansion (Figure 6a-d).

**Figure 6.**
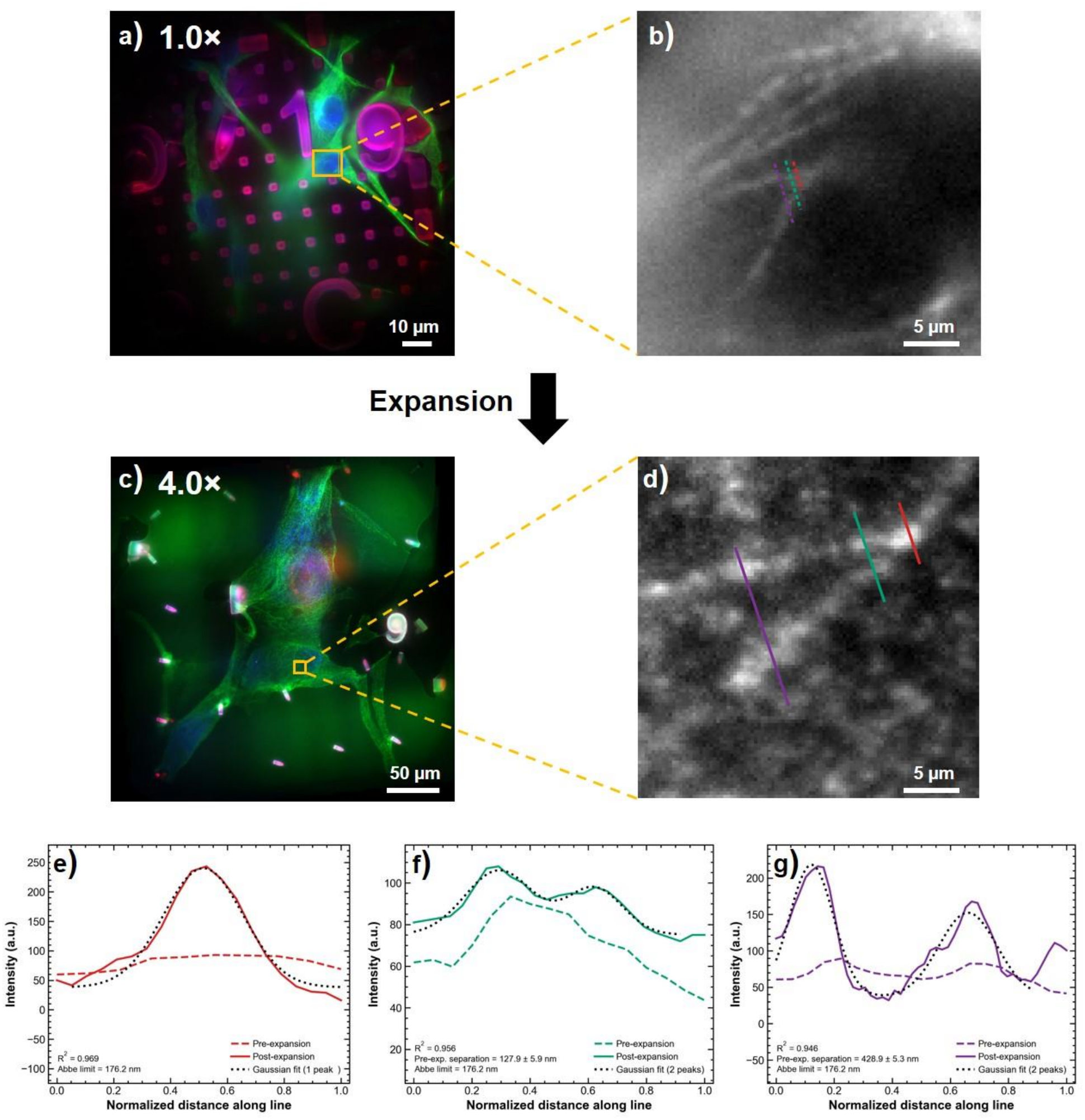
Tensile Expansion Microscopy enables resolution of closely spaced microtubular structures in fixed NIH 3T3 fibroblasts. Representative fluorescence microscopy images of fixed NIH 3T3 cells immunostained for α-tubulin (green) and lamin B2 (blue), with fluorescent two-photon lithography fiducial landmarks (magenta), before (a, 1.0×) and after (c, 4.0×) tensile expansion. (b, d) Magnified grayscale images of the selected microtubular region before and after expansion, respectively. The red, green, and purple lines indicate the positions of the three fluorescence intensity profiles presented in (e), (f), and (g), respectively. Dashed colored curves represent pre-expansion intensity profiles, solid colored curves represent post-expansion profiles, and black dotted curves represent Gaussian fits to the post-expansion data. While the red line section remains unresolved after expansion, the green and purple line sections exhibit distinguishable fluorescence peaks with expansion-corrected separations of 128 ± 6 nm and 429± 5 nm, respectively. The calculated Abbe diffraction limit is 176.2 nm. Scale bars are indicated in each microscopy panel.

To evaluate how hydrogel-mediated expansion translates into improved spatial discrimination of cellular structures, fluorescence intensity profiles were extracted at three positions along a selected microtubular region exhibiting different degrees of spatial separation (Figure 6e-g). While one line section retained a single unresolved fluorescence peak after expansion (Figure 6e), the other two exhibited distinguishable peaks that were fitted using two Gaussian components (Figure 6f,g). Accounting for the 4.0× expansion factor, the corresponding estimated separations in the unexpanded state were 128 ± 6 nm and 429 ± 5 nm, respectively. Notably, the former lies below the calculated Abbe diffraction limit of 176.2 nm, demonstrating the ability of the hydrogel-mediated expansion to facilitate sub-diffraction imaging. These observations are consistent with the resolution enhancement previously demonstrated in our TExM studies.^[8,9]^ Importantly, the present results establish the functional relevance of the hydrogel design criteria identified throughout this work, linking tensile toughness, mechanical extensibility, and resistance to macroscopic fracture directly to the material requirements for super-resolution imaging.

In sum, these results establish the optimized Alg-Ca^2+^/PAAm DN hydrogel as a highly functional and versatile substrate for TExM and TExMS across diverse biological specimens, ranging from bacterial microcolonies to living and fixed mammalian cells. By combining high mechanical extensibility, toughness, and compatibility with different biological environments, the hydrogel supports large multiaxial deformation while enabling fluorescence imaging, subcellular super-resolution analysis, and fixation-free mass spectrometry imaging, thereby providing a robust materials foundation for both techniques across a broad range of biological systems and imaging modalities.

## 5. Conclusions

This work establishes Alg-Ca^2+^/PAAm double-network hydrogels as engineered functional components of Tensile Expansion Microscopy rather than passive stretchable supports. The material requirements are defined by the operating conditions of the technology: the substrate must tolerate grip-associated stress concentrations, remain compliant enough for nine-arm iris actuation, sustain large multiaxial deformation to achieve expansion for imaging, and retain mechanical functionality after exposure to biological media. Beyond these mechanical requirements, the hydrogel must also be compatible with biological culture conditions and offer a versatile surface amenable to chemical functionalization with adhesion-promoting molecules, enabling stable attachment of biological specimens during culture and tensile expansion.

Reliable fabrication under ambient conditions is achieved by combining increased APS/TEMED concentrations with a low-oxygen-permeability aluminum–glass molding assembly, avoiding precursor purging and specialized inert-atmosphere processing. Standardization of the post-Ca^2+^ equilibration period further provides a reproducible mechanical state for material evaluation. Across the investigated formulations, Ca^2+^ treatment produces formulation-dependent tradeoffs between stiffness and extensibility. Young’s modulus alone is therefore insufficient for application-based selection, whereas tensile toughness provides a more informative screening metric. DN-Medium-12 reaches 2.19 ± 0.12 MJ m^-3^ and sustains approximately 4.2× iris-mediated expansion without visible macroscopic fracture. The Ca^2+^-dependent G″ overshoot, absent in non-Ca^2+^-treated controls, further supports reversible Alg-Ca^2+^ interactions as a major source of nonlinear dissipation.

Biological conditioning introduces an additional operational constraint. Water, LB, and DMEM alter swelling, stiffness, and apparent mechanically effective network connectivity, but conditioned hydrogels retain Ca^2+^-associated nonlinear dissipation and remain capable of approximately 4.2× multiaxial expansion. The optimized substrates also support tensile fluorescence imaging of bacterial microcolonies and mammalian cells.

Together, these findings define four practical design criteria for TExM substrates: reliable ambient fabrication, controlled post-crosslinking equilibration, toughness-based mechanical selection, and validation after exposure to the intended biological environment. Among the formulations capable of approximately 4.2× tensile expansion, the lowest measured toughness was 0.89 ± 0.11 MJ m^-3^ (DN-Soft-15), suggesting that an empirical toughness on the order of 0.9 MJ m^-3^ may serve as a practical starting point for TExM substrate design. This materials-to-technology framework provides a basis for more reproducible tensile-expansion imaging and for extending mechanically driven magnification to biological workflows that require controllable deformation, live-sample compatibility, or multimodal analysis with different cell types or tough hydrogel networks.

## 6. Experimental section

### Materials

Alginic acid sodium salt from brown algae (Alg; CAS: 9005-38-3), acrylamide electrophoresis reagent (AAm; CAS: 79-06-1), N,N’-methylenebisacrylamide (MBA; CAS: 110-26-9), N,N,N’,N’-Tetramethylethylenediamine (TEMED; CAS: 110-18-9) and ammonium persulfate (APS; CAS: 7727-54-0) were purchased from Sigma Aldrich. Calcium sulfate dihydrate (CaSO_4_.2H_2_O; CAS: 10101-41-4), 4-(2-hydroxyethyl)-1-piperazineethanesulfonic acid-buffered saline (HEPES-buffered saline; Thermo Scientific, pH 6.5; CAS: 7365-45-9), Lysogeny broth, Miller (LB; Fisher bioreagents; Cat. No. BP1426-500) and Dulbecco’s Modified Eagle Medium (×1) with 4.5 g/L D-glucose, L-glutamine, 110 mg/L sodium pyruvate (DMEM; Gibco; Cat. No. 11995-065) were purchased from Thermo Scientific. Argon (Ar; 99.99% purity) was purchased from Airgas. All samples were prepared with Type I water purified to 18.2 MΩ on an Elga Chorus system unless noted otherwise

### Preparation of stock solutions

#### Alginate stock solution

To prepare 2.9 wt.% Alg stock solution, 100 g of water was first measured into a glass reagent bottle (Fisherbrand™, Fisher Scientific). Then, using weighing paper, 3 g of the Alg was measured out and was then slowly added to the water while maintaining vigorous magnetic stirring at 400-500 rpm. Stirring was crucial to ensure good dispersion of the Alg into the water. Once all the Alg was added, the bottle was closed and sealed with parafilm tape. Stirring continued vigorously until an increase in the viscosity of the solution was observed. At this point, the stirring velocity was decreased to 50 rpm to avoid shear-induced scission of the Alg chains, which would alter the rheological properties of the precursor solution. The slow mixing was allowed to progress overnight. Once the solution became completely homogeneous, it was stored at room temperature for no more than 1 week.

#### Acrylamide stock solution

Depending on the target hydrogel formulation (soft, medium or stiff), different stock solution concentrations were used. For the soft and medium formulation, a stock solution of 28.6 wt.% AAm was prepared. First, 50 mL of water was added to a glass reagent bottle. Next, 20 g of AAm was measured and added to the water. The mixture was stirred vigorously at 300-400 rpm for approximately 1 hour while covered with aluminum sheet to to minimize light exposure as a precaution, given the reported susceptibility of PAAm-based materials to UV-induced degradation.^[49]^ For the stiff hydrogel formulation, 50 wt.% (25 g AAm + 25 g water) AAm stock solutions were used. Given the fact that AAm dissolution in water is an endothermic process, the 50 wt.% mixtures were placed in water baths at 40°C under 300–400 rpm stirring to promote complete dissolution. Once homogeneous and transparent, the AAm stock solutions were used for hydrogel preparation. When not used, the stock solutions were covered with aluminum sheet and stored at 4°C. The transparency of the AAm stock solutions was always re-evaluated before every utilization.

#### N,N’-methylenebisacrylamide stock solution

A stock solution of 2 wt.% MBA was prepared as follows. To start, 0.2 g of MBA was added into a 25 mL conical tube (Eppendorf). Then, 10 mL of water was added using a 10 mL pipette, and mixing was performed under vigorous stirring (400 rpm) for about 1 hour using a small stirring bar. Once the MBA solution became homogeneous and transparent, it was stored in the fridge at 4 °C. As a precaution, the MBA stock solution was protected from light, considering that UV-induced degradation involving amide-group hydrolysis has previously been reported for MBA-crosslinked hydrogels.^[50]^ Similar to AAm stock solutions, the transparency of MBA stock solutions were always evaluated before use.

#### Ammonium persulfate stock solution

To prepare a stock solution of 9 wt.% APS, 0.2 g of APS was added to a 25 mL conical tube (Eppendorf). Following this, 2 mL of water was added using a pipette, and the mixture was vortexed for 5 minutes, as APS is very hydrophilic and dissolves rapidly in water. The APS stock solution was freshly prepared before each hydrogel precursor solution preparation and could not be stored.

### Preparation of alginate-Ca^2+^/polyacrylamide double network hydrogel

Alg-Ca2^+^/PAAm DN hydrogels were synthesized using three distinct formulations, designated as DN-Soft, DN-Medium and DN-Stiff, corresponding to total polymer concentrations of 10.6 wt.%, 12.4 wt.% and 23.4 wt.%, respectively. Across DN-Soft and DN-Medium, the mass ratio of AAm to Alg was maintained at 5.9 while it was fixed at 13.6 for DN-Stiff formulation. The concentration of MBA was fixed at 0.073 wt.% relative to the weight of AAm for DN-Soft and DN-Medium, and 0.05 wt.% relative to the weight of AAm for DN-Stiff. The concentration of APS was fixed at 0.58 wt.% relative to the weight of AAm for DN-Soft and DN-Medium, and 0.4 wt.% relative to the weight of AAm for DN-Stiff. Furthermore, the concentration of TEMED was fixed at 0.61 wt.% relative to the weight of AAm for DN-Soft and DN-Medium, and 0.43 wt.% relative to the weight of AAm for DN-Stiff. The density of TEMED (0.78 g/cm^3^ at 20°C) was considered in all the calculations of the required volumes.

An example of a 42.68 mL of DN-Medium precursor solution preparation is detailed as follows. First, 26.63 g of the Alg stock solution was measured and added to a 100 mL glass reagent bottle with screw cap (Fisherbrand™, Fisher Scientific). The Alg was dispensed from the stock solution using a 30 mL BD Luer-Lok™ plastic sterile syringe without a needle, with the weight precisely controlled on a digital scale. Subsequently, 15.56 mL of the 28.6 wt.% AAm stock solution were added using a volumetric pipette. Following this, 280.1 μL of the APS stock solution and 171.2 μL of the MBA stock solution were added using micropipettes. After the addition of all components, the reagent bottle was sealed with a screw cap, wrapped in an aluminum sheet and gently shaken by hand in a circular motion for 1 minute. The solution was then subjected to magnetic stirring at a low velocity (50-100 rpm) for 30 minutes to ensure homogeneity. The DN-Soft formulation was prepared following the same procedure as described for DN-Medium. However, for DN-Soft, an additional 7.32 mL of water was added to the precursor solution to adjust the total polymer concentration to 10.6 wt.%.

Following the 30 minutes stirring period, 36.14 μL of TEMED was added to the solution of DN-Soft and DN-Medium. The mixture was again gently shaken by hand for 1 minute before being stirred magnetically at 100 rpm for 15 minutes. Once the precursor solution was homogeneous after TEMED addition, it was poured into the desired mold. A typical molding assembly consisted of a circular mold laser-cut from a 1.5 mm-thick silicone sheet (Grace Bio-Labs, product no. 664283) to a diameter of 50 mm using an Epilog Fusion Pro 48 laser cutter. The mold was placed on a glass plate lined with a crystalline polyethylene terephthalate (PET) film purchased from Amazon. The mold was then sealed by placing a second glass plate, also covered with a PET sheet, on top of the silicone mold, creating a ’’sandwich’’ structure (Figure 1). This step is critical to minimizing the quenching of the FRP by oxygen in the air.^[27]^ This assembly was then secured with large office binder clips. The precursor solution was placed in an oven at 35°C for 5 hours to achieve simultaneous FRP of AAm and covalent crosslinking with MBA, resulting in the formation of the PAAm covalently crosslinked network. The samples were then left to equilibrate overnight at room temperature to ensure complete network stabilization. After this period, the hydrogels were carefully peeled from the mold. DN-Soft was immersed in a 20 mM CaSO_4_·2H_2_O slurry for 15 minutes, while DN-Medium was immersed for 12 minutes, yielding the formation of the Alg-Ca^2+^ ionically crosslinked physical network and thus Alg-Ca^2+^/PAAm DN hydrogel.

Due to the relatively higher polymer concentration, the DN-Stiff preparation protocol is slightly different. An example of a 9.48 mL precursor solution preparation is detailed as follows. 5.33 g of Alg stock solution was measured and added to 25 mL PYREX® round media storage bottle (The Lab Depot) using a 10 mL BD Luer-Lok™ plastic sterile syringe without a needle. After that, 4 mL of the 50 wt.% AAm stock solution were added using a volumetric pipette followed by 55 μL of MBA and 90 μL of APS . The bottle was then sealed and covered with an aluminum sheet and subjected to magnetic stirring under 100 rpm for 45 minutes. Subsequently, 11.61 μL of TEMED was added dropwise while distributing the droplets across the mixture surface to promote uniform incorporation. After TEMED addition, the bottle was sealed, and the stirring bar was gently rotated for 1 minute using an external magnet to homogenize the mixture while minimizing air bubble formation. The solution was poured into the mold and the same steps were then followed with a 10 minute soak in the 20 mM CaSO_4_·2H_2_O slurry for 10 minutes to form the Alg-Ca2^+^/PAAm DN-Stiff hydrogel.

### Rheology

Rheological measurements were performed using an Anton Paar MCR 503 strain-controlled rheometer equipped with a 50 mm parallel-plate geometry for non-swollen hydrogels and 20 mm parallel-plate geometry for all hydrogels investigated in the swelling study, including the as-prepared reference. To minimize wall slip, 400-grit sandpaper was affixed to both plate surfaces. The measurement gap was set by applying a normal force of 0.5 N for non-swollen hydrogels during formulation screening and 0.25 N for all hydrogels investigated in the swelling study, including the as-prepared reference. Before each measurement, the samples were equilibrated for 15-30 min to allow the normal force to stabilize. Strain-amplitude sweeps were first conducted at a fixed frequency of 10 rad/s to determine the linear viscoelastic regime (LVER). Frequency sweeps were subsequently performed within the LVER at a strain amplitude of 0.5% over an angular-frequency range of 0.01-100 rad.s^-1^. All measurements were conducted at 20 °C.

### Mechanical Testing

Tensile specimens of the Alg-Ca^2+^/PAAm hydrogels were prepared using a dog-bone-shaped mold based on the ASTM D638 Type V geometry, with a specimen thickness of 1.5 mm (Figure 1b). The molds were fabricated from anodized aluminum by JLCCNC using computer numerical control machining. Uniaxial tensile tests were performed using a Model 43 universal testing machine (MTS Systems Corporation) equipped with a 44.48 N load cell. Following calcium soaking, the hydrogel specimens were transferred to closed, humidified Petri dishes and equilibrated for 90 minutes at room temperature before tensile testing. Humidity was maintained using a damp Kimwipe attached to the inner surface of the lid without contacting the specimens. The dishes were sealed with Parafilm and covered with aluminum foil to minimize dehydration and environmental fluctuations.

To avoid direct contact between the soft hydrogel specimens and the pneumatic grips, each specimen was manually secured within a customized aluminum gripping fixture lined with sandpaper at the specimen-contacting surfaces. The fixture was subsequently mounted within the pneumatic grips of the testing machine. The sandpaper-lined surfaces were used to increase interfacial friction and reduce specimen slippage, grip-induced damage during tensile testing, and associated measurement artifacts. The engineering strain was calculated as *ε* = Δ*l/l*_0_, where Δ*l* is crosshead displacement length during deformation and *l*_0_ is the initial gauge length measured with a digital caliper before testing. The nominal tensile stress was calculated as σ = F/A_0_, where F is the measured force and A_0_ is the initial cross-sectional area of the specimen. Toughness, or absorbed energy per unit volume, was determined by integrating the area under the stress–strain curve. The crosshead speed was fixed at 100 mm·min^-1^. All measurements were performed in triplicate, and the corresponding standard deviations are reported in the figures.

### Biological-media conditioning of DN hydrogels

The conditioning steps were selected to reproduce the principal aqueous environments encountered during the standard OVCAR8-RFP and *Vibrio cholerae* culture workflows. To isolate the effects of the buffers and culture media on the swelling state and bulk mechanical properties of the Alg-Ca^2+^/PAAm DN hydrogels, all samples used for rheological characterization were conditioned in the absence of cells or bacteria. Acellular hydrogels were exposed to the corresponding aqueous and DMEM conditioning environments. Steps involving surface treatments for immobilizing cellular adhesion motifs using sulfo-SANPAH and fibronectin as described in the TExMS protocol were confined primarily to the hydrogel surface and involved relatively small solution volumes <1 mL and were not considered.^[10]^ Therefore, the present analysis focuses primarily on the changes associated with prolonged aqueous and culture-medium conditioning. For conditions corresponding to OVCAR8-RFP the samples rinsed three times with 50 mM HEPES-buffered saline, the hydrogels were fully immersed in 7 mL DMEM and incubated for 24 hours at 37 °C and 5% CO_2_. For conditions corresponding to the *Vibrio cholerae* workflow, acellular hydrogel disks of the same initial dimensions were incubated in 7 mL 0.5× LB for 24 hours at 30 °C. The 0.5× LB medium was prepared by diluting LB 1:1 with water.

### Estimation of polymer volume fractions

After soaking in the biological media, the hydrogel samples were rinsed with water and gently blotted with Kimwipes to remove excess liquid from their surfaces. The samples were then cut into 20 mm diameter disks to match the rheometer geometry. The swollen mass of each disk, *m_s_*, was measured using a digital balance. Following the rheological measurements, the samples were carefully recovered, placed in glass Petri dishes, and dried in an oven at 40 °C for seven days. The dry mass, *m_d_*, was defined as the constant final mass obtained from three consecutive measurements. The solvent *m_solvent_* mass was calculated as:

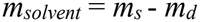

Furthermore, the polymer volume fraction was calculated as follows:

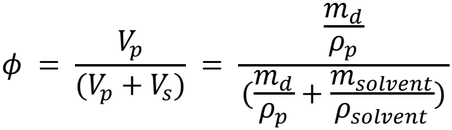

with *V_p_* and *V_s_* are the polymer and solvent volumes, respectively and *ρ_solvent_* is the solvent density. The effective density of the combined Alg-PAAm polymer network, *ρ_p_*, was estimated using the reciprocal rule of mixtures:

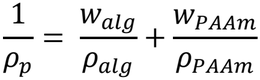

*w_alg_* and *w_PAAm_* denote the weight fraction of Alg and PAAm, respectively, and *ρ_alg_* and *ρ_PAAm_* are the densities of Alg and PAAm, respectively. According to literature, *ρ_alg_* = 1.6 g/cm^3^ and *ρ_PAAm_* = 1.3 g/cm^3^.^[51–55]^ Each condition was evaluated in triplicate. Therefore, polymer volume fractions are reported as mean ± standard deviation.

To account for non-polymeric solids originating from DMEM and LB, an identical volume of each media was dried separately under the same conditions, and the remaining solid residue was weighed. Because the hydrogels were allowed to reach swelling equilibrium (*m_s_* was quasi constant after 24 hours of soaking in DMEM and LB), as a first-order correction, the effective concentration of dissolved medium components within the equilibrated hydrogel was assumed to be approximately equal to that of the surrounding medium. Based on the swollen hydrogel volume and the soaking-medium volume, the amount of medium-derived solids retained within each hydrogel was estimated and subtracted from *m_d_*\*. The corrected dry mass *m_d_* was then used to calculate the polymer volume fraction. The density of DMEM and LB were considered equal to 1.01 g/cm^3^.^[55]^

### Mammalian cell culture and sample preparation

HeLa cells expressing tubulin-mClover3 were cultured directly on the hydrogel surface following our previously reported cell culture protocol.^[8,9]^ NIH 3T3 fibroblasts were cultured, fixed, immunostained, and incorporated into the hydrogel following the previously established TExM protocol.^[8]^ OVCAR8-RFP cells^[56]^ were cultured on hydrogels functionalized with sulfo-SANPAH and fibronectin, as described in our previous TExMS study.^[10]^

### Bacterial sample preparation

Fluorescently labeled *Vibrio cholerae*, previously described by Zamorano-Sánchez et al.,^[57]^ was used to evaluate the compatibility of the optimized DN hydrogel with bacterial specimens. Microcolonies were cultured directly on freshly prepared DN-Medium-12 hydrogels, without prior soaking, for 24 h in 0.5× LB at 30 °C. Representative fluorescence images were acquired before and after multiaxial tensile expansion of the hydrogel.

### Fabrication of fluorescent fiducial markers

Fluorescent fiducial markers were fabricated by two-photon lithography using a Nanoscribe Photonic Professional GT2 system and an IP-Visio photoresist containing Atto 633 fluorescent dye. The markers were incorporated into the hydrogels following our previously reported procedure.^[8]^

### Fluorescence microscopy for live HeLa and fixed NIH 3T3 cells

Fluorescence imaging of live HeLa cells and fixed NIH 3T3 fibroblasts was performed using a custom-built wide-field fluorescence microscope based on an inverted Olympus IX83 microscope (Olympus, Japan). The microscope was equipped with 488 nm (Toptica iBeam Smart), 561 nm (CNI), and 633 nm (Toptica iBeam Smart) excitation lasers and operated in epifluorescence mode. Imaging was performed using 20×/0.50 NA air objectives or a 100×/1.49 NA oil-immersion objective (Olympus). Fluorescence signals were collected using a Photometrics Prime 95B scientific CMOS camera. Cell images were acquired with an exposure time of 150 ms per frame, and 20 consecutive frames were summed to improve image quality. Microscope operation and image acquisition were controlled using Micro-Manager 2.0 software.

### Fluorescence microscopy for Vibrio cholera microcolonies and OVCAR8-RFP cells

Fluorescence imaging of RFP-expressing OVCAR8-RFP cells was performed using a LAXCO SLi3Pro microscope (LAXCO, USA) equipped with a 40×/0.65 NA objective. Images were acquired using a SeBa Cam Cool 1.7 MP camera (S/N: C2211211201; USB 3.0; DC 12 V/3 A) with a 45 mm LBD filter. Imaging of *V. cholerae* microcolonies was performed using a Zeiss AxioImager Z2 Widefield Microscope (Zeiss, Germany) equipped with a 2.5×/0.12 NA objective and images were acquired using a Zeiss AxioCam 506 6 MP camera. Images were processed using the FIJI distribution of ImageJ (https://imagej.net/software/fiji/).

## Author Contributions

M.Z., V.V., R.A., D.L., and L.K. contributed to the conceptualization of the study and interpretation of the results. M.Z. performed hydrogel formulation, rheological characterization, mechanical testing, and swelling experiments, as well as the analysis of the corresponding data. M.Z. wrote the original manuscript draft. V.V., D.L., R.A., J.G., and E.O. conducted fluorescence microscopy experiments and acquired images of live HeLa cells, fixed NIH 3T3 fibroblasts, OVCAR8-RFP cells, and Vibrio cholerae for Section 4. L.K. reviewed and edited the manuscript. L.K. and L.S. acquired funding. All authors reviewed and approved the final manuscript.

## Acknowledgments

This research was supported by an Allen Distinguished Investigator Award, a Paul G. Allen Frontiers Group advised grant of Allen Family Philanthropies, a Scialog program jointly sponsored by Research Corporation for Science Advancement and the Gordon and Betty Moore Foundation (grant number 28410), and NIH grants R35GM142466 (NIGMS) and T32HD108079 (NICHD). We also thank Professor Yi Zhang and Dr. Dechen Fu for providing fluorescently labeled HeLa cells. The NIH 3T3 rd12 cells were a gift from Dr. Krzysztof Palczewski of UC Irvine. We thank Professor Joao Maia for providing access to the rheology platform and the Advanced Manufacturing and Mechanical Characterization Research Center (AMMRC) for providing access to mechanical testing facilities, particularly Richard Tomazin for his technical training and invaluable support in troubleshooting experimental issues. We also thank Benjamin Abrams at the UC Santa Cruz Life Sciences Microscopy Center (RRID: SCR_021135) for technical support. Finally, we thank Dr. Zechariah Pfaffenberger for consultation on the microscope and the members of the entire Kisley lab for discussion.

## Data Availability Statement

The data that support the findings of this study are available from the corresponding author upon reasonable request.

