## Supporting Information for "Optimizing Double Network Hydrogels for Tensile Expansion Microscopy and Cell Culture"

Correspondence: Marouen Zammali (marouen.zammali@case.edu) and Lydia Kisley (lydia.kisley@case.edu)

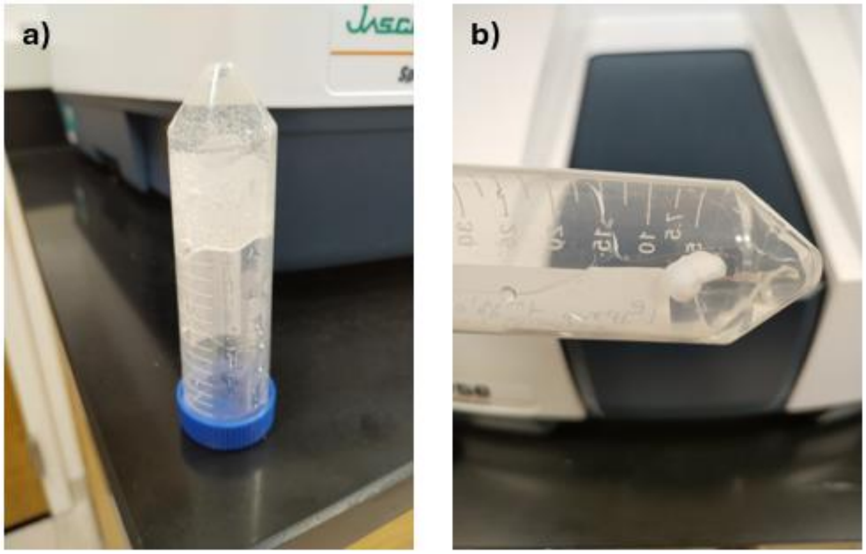


**Figure S1.** a) Gelation of precursor solution after 7 minutes of argon purging at room temperature; b) absence of gelation of the non-purged precursor solution after 15 hours at room temperature led to no gelation with the solution remaining liquid.

| TEMED (wt.%)<br>APS (wt.%) | 0.25 | 0.2 | 0.15 | 0.1 | 0.05 |
| --- | --- | --- | --- | --- | --- |
| **0.2** | Fast | Fast | Fast | Fast | Fast |
| **0.15** | Fast | Fast | Moderate | Moderate | Incomplete |
| **0.1** | Fast | Fast | Moderate | Inconsistent | Incomplete |
| **0.05** | Fast | Fast | No gelation | Inconsistent | Incomplete |

**Table S1.** Qualitative description of the gelation kinetics of AAm versus APS and TEMED concentrations: fast ~ < 10 min range, moderate ~ 15-20 min range.

### Note S1

When argon (or nitrogen) gas is bubbled through the solution, it continuously displaces the dissolved oxygen molecules via diffusion and convection processes, lowering the oxygen concentration. Because argon is chemically inert, it does not interfere with the redox initiator system (APS/TEMED) or with monomer reactivity. Yet, simple Ar bubbling could have reproducibility challenges due to the time between bubbling and casting. To this end, and to adopt the glovebox/glove bag method, it is essential to achieve better control over the gelation kinetics of the PAAm hydrogel, as the initial gelation time of approximately 7 minutes is too short given that multiple manipulations are required after argon purging of the precursor solution (e.g., centrifugation, transfer into the glovebox/bag, applying multiple vacuum/argon purge cycles, casting the solution into molds and sealing, and placing the molds into an oven to complete the FRP). In this context, formulations with different APS and TEMED concentrations were qualitatively evaluated to optimize the gelation time (Table S1). For TEMED concentrations of 0.25 and 0.20 wt.%, polymerization and gelation of AAm consistently occurred within approximately 10 minutes after argon bubbling of the precursor solution, irrespective of the APS concentration. Similarly, an APS concentration of 0.20 wt.% led to rapid PAAm hydrogel formation within the same 10-minutes range for all tested TEMED concentrations. In contrast, at a very low TEMED concentration of 0.05 wt.% and APS concentration of 0.15 wt.% or lower, incomplete gelation was observed even after 15 hours at room temperature. Interestingly, the combination of 0.15 wt.% APS and 0.15 wt.% TEMED resulted in a moderate gelation time of approximately 15-20 minutes, suggesting a slowdown of the polymerization and gelation kinetics of PAAm network. Furthermore, by reducing the argon bubbling duration from 5 minutes to 90 seconds, the gelation time was extended to around 40 minutes to allow the completion of subsequent handling yielding a complete formation of PAAm hydrogel when the precursor solutions were drop-cast in a glove box and glove bag as shown in the following figure S2.

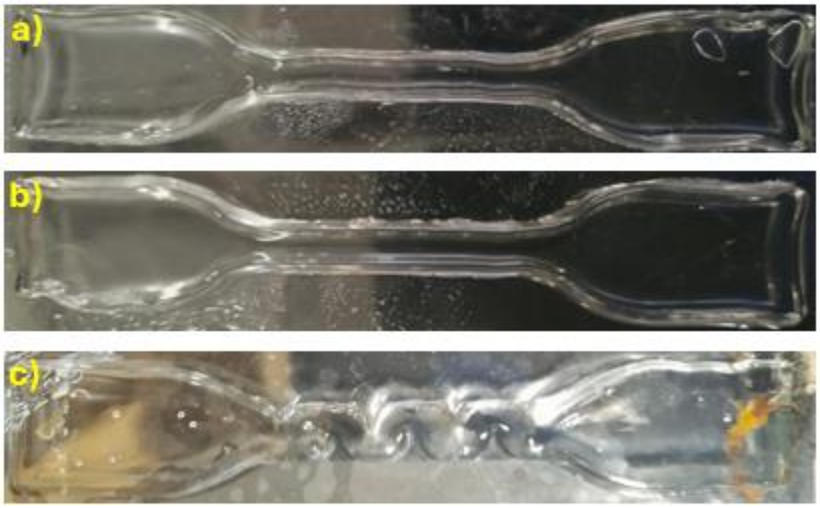


**Figure S2.** Effect of the preparation protocol on the formation of PAAm hydrogel where AAm + Alg = 10.56 wt.%, MBA = 0.073 wt.%, APS = 0.32 wt.% and TEMED = 0.25 wt.%: a) dogbone hydrogel sample prepared from Ar-purged solution and drop-casted in glovebox; b) dogbone hydrogel sample prepared from Ar-purged solution and drop-casted in glove bag; c) dogbone hydrogel sample prepared from non-Ar purged precursor solution in ambient air.

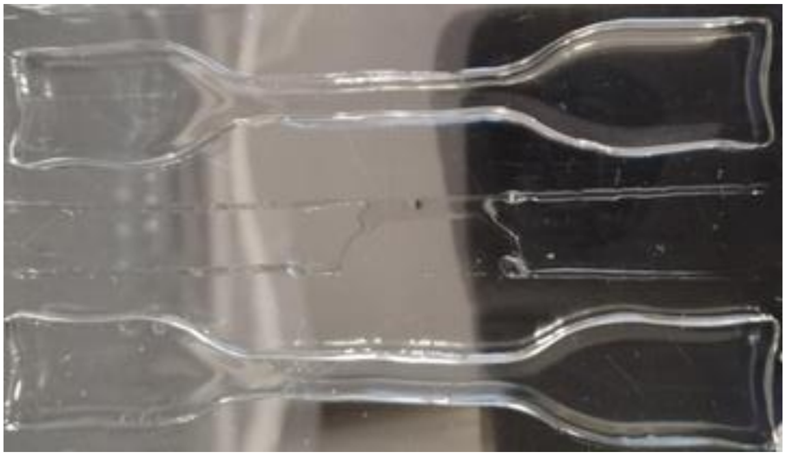

**Figure S3.** Gelation of PAAm dogbone hydrogel samples prepared from non-Ar purged precursor solution where AAm + Alg = 10.56 wt.%, MBA = 0.073 wt.%, APS = 0.58 wt.% and TEMED = 0.61 wt.%.

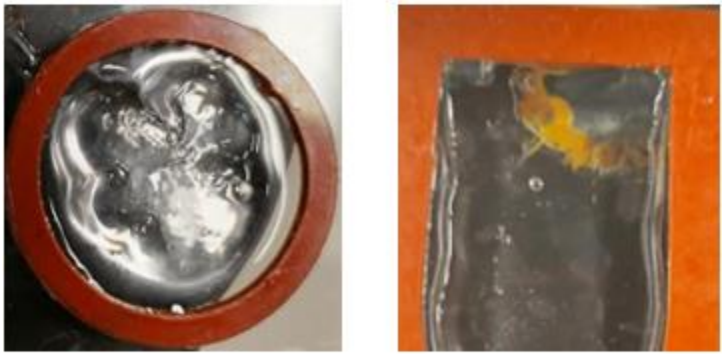

**Figure S4.** Gelation of PAAm within a silicon mold where AAm + Alg = 10.56 wt.%, MBA = 0.073 wt.%, APS = 0.58 wt.% and TEMED = 0.61 wt.%. The gelation of PAAm does not occur in the vicinity of the silicon mold.

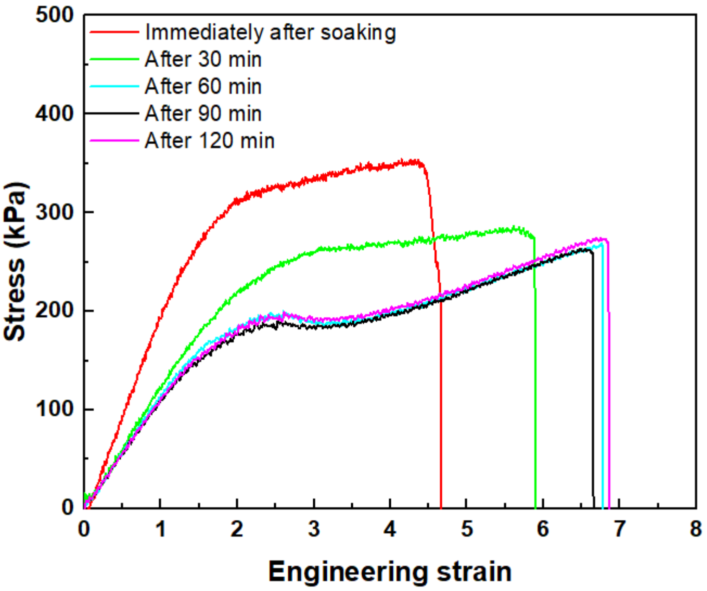


**Figure S5**. Effect of post-$Ca^{2+}$ equilibration time on the tensile response of Alg-$Ca^{2+}$/PAAm DN hydrogels. Representative stress-engineering strain curves obtained immediately after removal from the $CaSO_4$ slurry and after equilibration for 30, 60, 90, and 120 minutes in a closed, humidified Petri dish. The tensile response evolved substantially during the first 30 min, whereas the curves obtained after 60, 90, and 120 min nearly overlapped, indicating stabilization of the measured mechanical response after approximately 60 min.

#### Note S2

Because Alg crosslinking was induced by external immersion of the preformed Alg/PAAm hydrogel in a $CaSO_4$ slurry, the mechanical state of the hydrogel was not necessarily expected to become stationary immediately after removal from the crosslinking medium. The effect of the post-$Ca^{2+}$ equilibration time was therefore evaluated by performing tensile measurements immediately after soaking and after humidified equilibration periods of 30, 60, 90, and 120 min.

The specimen tested immediately after $Ca^{2+}$ soaking exhibited the highest stress response but failed at a comparatively low engineering strain. After 30 min of equilibration, the stress decreased while the failure strain increased, indicating that the hydrogel structure continued to evolve after removal from the calcium slurry. In contrast, the stress–strain curves obtained after 60, 90, and 120 min were nearly superimposable throughout the initial loading region, intermediate deformation regime, strain-hardening region, and final failure. These results indicate that the tensile response reached an approximately time-independent state after 60 min under the investigated conditions.

The observed evolution is consistent with continued redistribution of $Ca^{2+}$ and water within the hydrogel, reorganization of reversible Alg-$Ca^{2+}$ junctions, and relaxation of spatial gradients or internal stresses generated during external ionic crosslinking. These processes were not measured independently and are therefore presented as a mechanistic interpretation rather than direct evidence. Based on the convergence of the tensile curves, a post-$Ca^{2+}$ equilibration period of 90 min was selected for all subsequent tensile measurements. Extending the equilibration period to 120 min did not produce an appreciable additional change in the mechanical response.

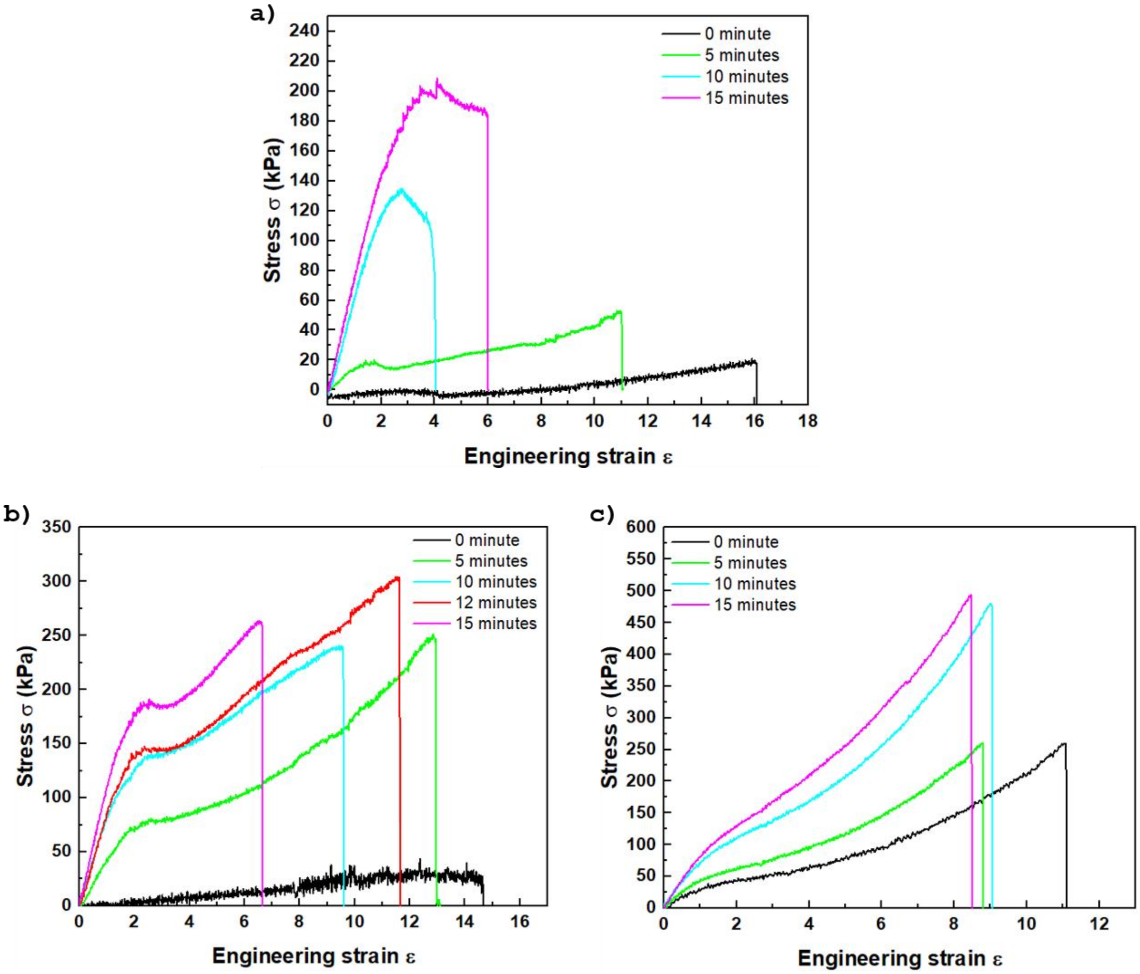


**Figure S6.** Formulation-dependent effect of $Ca^{2+}$-soaking time on the tensile response of Alg/PAAm hydrogels. Representative stress–engineering strain curves for (a) DN-Soft, (b) DN-Medium, and (c) DN-Stiff after different soaking times in 20 mM $CaSO_4$ slurry. Calcium-induced formation of the Alg-$Ca^{2+}$ network progressively altered the stress-bearing capacity and extensibility of each formulation. The balance between mechanical reinforcement and retained deformation resulted in formulation-specific conditions for optimal tensile toughness.

| | **DN-Soft** | | **DN-Medium** | | **DN-Stiff** | |
| --- | --- | --- | --- | --- | --- | --- |
| **Calcium soaking time (min)** | $E$ (kPa) | $U_T$ (MJ/$m^3$) | E (kPa) | $U_T$ (MJ/$m^3$) | E (kPa) | $U_T$ (MJ/$m^3$) |
| **0** | 1.75±1.02 | 0.0484±0.028 | 1.89±0.72 | 0.227±0.081 | 31.23±1.14 | 1.163±0.165 |
| **5** | 12.77±1.23 | 0.283±0.087 | 31.83±0.91 | 1.537±0.147 | 60.37±0.97 | 1.020±0.274 |
| **10** | 40.79±3.25 | 0.363±0.095 | 69.41±1.12 | 1.590±0.154 | 79.82±1.25 | 1.911±0.154 |
| **12** | - | - | 70.72±2.64 | 2.195±0.120 | - | - |
| **15** | 58.56±4.12 | 0.891±0.113 | 81.42±1.54 | 1.182±0.098 | 99.57±1.54 | 1.983±0.128 |

**Table S2.** Young’s modulus, $E$, and tensile toughness, $U_T$, of DN-Soft, DN-Medium, and DN-Stiff hydrogels as a function of $Ca^{2+}$-soaking time. Values are reported as mean ± standard deviation from three independent tensile measurements.

#### Note S3

The complete tensile responses of DN-Soft, DN-Medium, and DN-Stiff as a function of $Ca^{2+}$-soaking time are presented in Figure S6, while the corresponding Young’s modulus and tensile toughness values are summarized in Table S2. The effect of $Ca^{2+}$ soaking depended strongly on the composition of the underlying polymer network.

DN-Soft exhibited very limited stress-bearing capacity before $Ca^{2+}$ soaking, with $E$ = 1.75±1.02 kPa and $U_T$ = 0.048 ± 0.028 MJ $m^{-3}$. This behavior indicates that the relatively dilute PAAm network alone provided little resistance to tensile deformation. Progressive formation of the Alg-$Ca^{2+}$ network markedly reinforced the hydrogel. Young’s modulus increased to 12.77 ± 1.23, 40.79 ± 3.25, and 58.56 ± 4.12 kPa after 5, 10, and 15 min of $Ca^{2+}$ soaking, respectively. Tensile toughness followed the same increasing trend, reaching 0.891 ± 0.113 MJ $m^{-3}$ after 15 min. Thus, within the investigated range, DN-Soft benefited continuously from increasing ionic-network development, and the 15 min condition provided the most favorable combination of stress-bearing capacity and extensibility.

DN-Medium exhibited a nonmonotonic evolution of toughness despite a continuous increase in Young’s modulus. Before $Ca^{2+}$ soaking, the hydrogel was highly extensible but sustained only low tensile stress, resulting in $E$ = 1.89 ± 0.72 kPa and $U_T$ = 0.227 ± 0.081 MJ $m^{-3}$. After 5 and 10 min of $Ca^{2+}$ soaking, the modulus increased to 31.83 ± 0.91 and 69.41 ± 1.12 kPa, respectively, while toughness increased to approximately 1.54–1.59 MJ $m^{-3}$. The 12 min condition produced the highest toughness, 2.195 ± 0.120 MJ $m^{-3}$, while retaining a modulus of 70.72 ± 2.64 kPa. Extending the soaking time to 15 min further increased the modulus to 81.42 ± 1.54 kPa but reduced toughness to 1.182 ± 0.098 MJ $m^{-3}$ because failure occurred at substantially lower strain. These results demonstrate that $Ca^{2+}$ soaking beyond the formulation-specific optimum increased resistance to deformation while reducing the deformation accommodated before failure and, consequently, the total energy absorbed before rupture.

DN-Stiff displayed a distinctly different response. Even before $Ca^{2+}$ soaking, this formulation exhibited substantial stiffness and toughness, with $E$ = 31.23 ± 1.14 kPa and $U_T$ = 1.163 ± 0.165 MJ $m^{-3}$. This behavior indicates that the high-concentration PAAm phase already formed an effective load-bearing structure before development of the ionically crosslinked Alg network. The high AAm concentration and comparatively low MBA/AAm ratio are consistent with increased chain overlap and physical entanglement between PAAm network strands. These entanglements may contribute to load transfer, frictional energy dissipation, and strain hardening, although their contribution was not measured directly. Notably, DN-Stiff-0 sustained multiaxial expansion even without $Ca^{2+}$ soaking, consistent with the substantial tensile toughness of this formulation prior to ionic crosslinking.

After 5 min of $Ca^{2+}$ soaking, Young’s modulus increased to 60.37 ± 0.97 kPa, whereas toughness decreased slightly to 1.020 ± 0.274 MJ $m^{-3}$. This result indicates that initial ionic reinforcement increased stiffness without immediately improving the overall balance between stress and extensibility. At longer soaking times, toughness increased substantially, reaching 1.911 ± 0.154 and 1.983 ± 0.128 MJ $m^{-3}$ after 10 and 15 min, respectively. Although DN-Stiff-15 exhibited the highest mean toughness, its modulus increased to 99.57 ± 1.54 kPa, compared with 79.82 ± 1.25 kPa for DN-Stiff-10. The relatively small additional increase in toughness was therefore accompanied by a substantial increase in resistance to deformation.

This distinction was important for practical multiaxial expansion. The greater stiffness of DN-Stiff-15 generated excessive resistance during iris-mediated expansion and made it more difficult to reach the target expansion. In contrast, DN-Stiff-10 retained similarly high toughness while remaining sufficiently compliant for reliable expansion. Consequently, DN-Stiff-10 was selected as the application-optimized condition, based on its balance of tensile toughness, stiffness, extensibility, and compatibility with the mechanical limits of the iris device.

Overall, these results demonstrate that the optimal $Ca^{2+}$-soaking time cannot be selected from stiffness alone. Instead, it depends on the formulation-specific balance among stress-bearing capacity, extensibility, toughness, and compatibility with the mechanical expansion device.

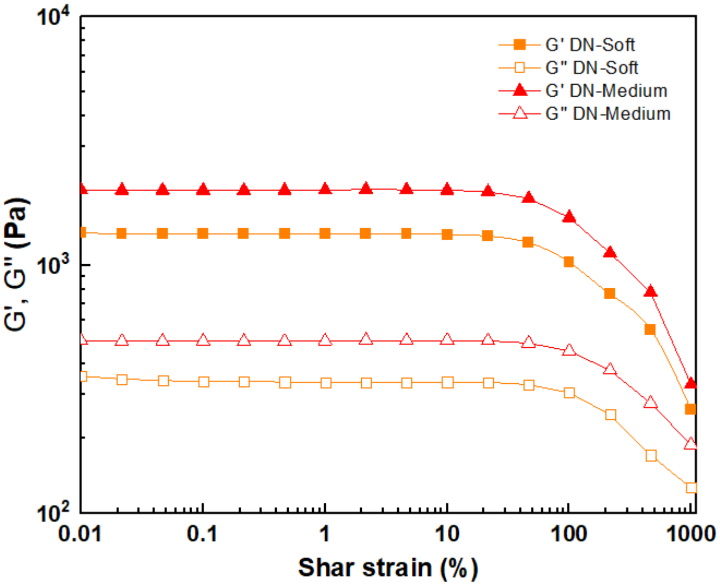


**Figure S7.** Strain-amplitude sweeps of DN-Soft and DN-Medium showing the absence of $G''$ overshoot in the absence of $Ca^{2+}$ soaking**.**

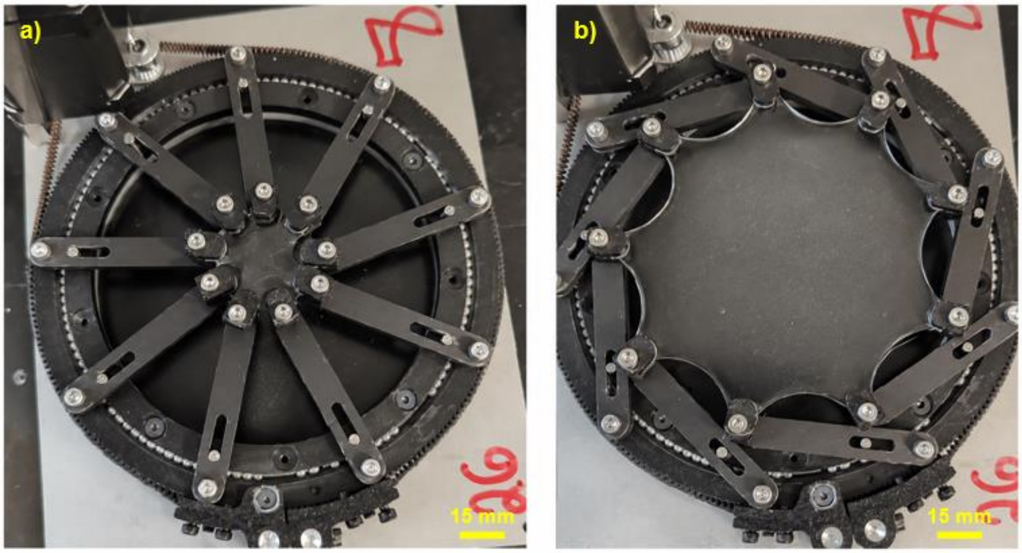


**Figure S8.** Multiaxial expansion of DN-Stiff without $Ca^{2+}$ crosslinking. Representative photographs of the DN-Stiff-0 hydrogel mounted in the nine-arm TExM iris (a) before and (b) after multiaxial tensile expansion. The hydrogel retained its macroscopic structural integrity despite the absence of $Ca^{2+}$-mediated ionic crosslinking, consistent with its relatively high initial tensile toughness. Scale bars: 15 mm.

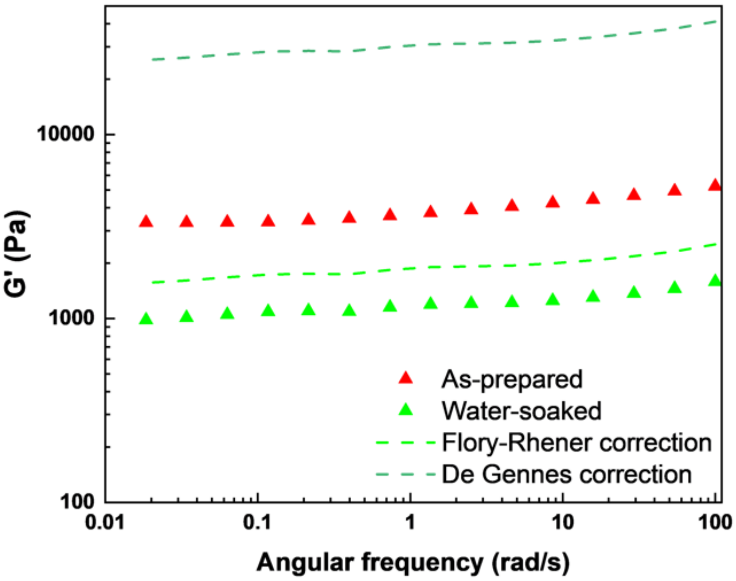


**Figure S9.** Comparison of Flory-Rehner and De Gennes scaling corrections applied to the water-soaked hydrogels relative to the as-prepared state.

#### Note S4

As shown in Figure S9, the Flory–Rehner model substantially undercorrected the measured modulus (light green dashed line); whereas the de Gennes’ exponent overcorrected it (dark green dashed line). The two neutral-network models therefore acted as lower and upper bounds but did not reproduce the mechanical response of the water-swollen DN hydrogel. This result is physically reasonable because the present material is not a neutral, homogeneous network. The covalent PAAm network is interpenetrated by a charged Alg network containing ionized carboxylate groups and reversible $Ca^{2+}$ junctions. In water, weak screening of the unbound carboxylate groups promotes electrostatic repulsion and stretching of the Alg chains. The deformation of this charged network also constrains the surrounding PAAm network, making the swelling response different from that predicted for either ideal Gaussian strands or neutral semi-dilute chains.

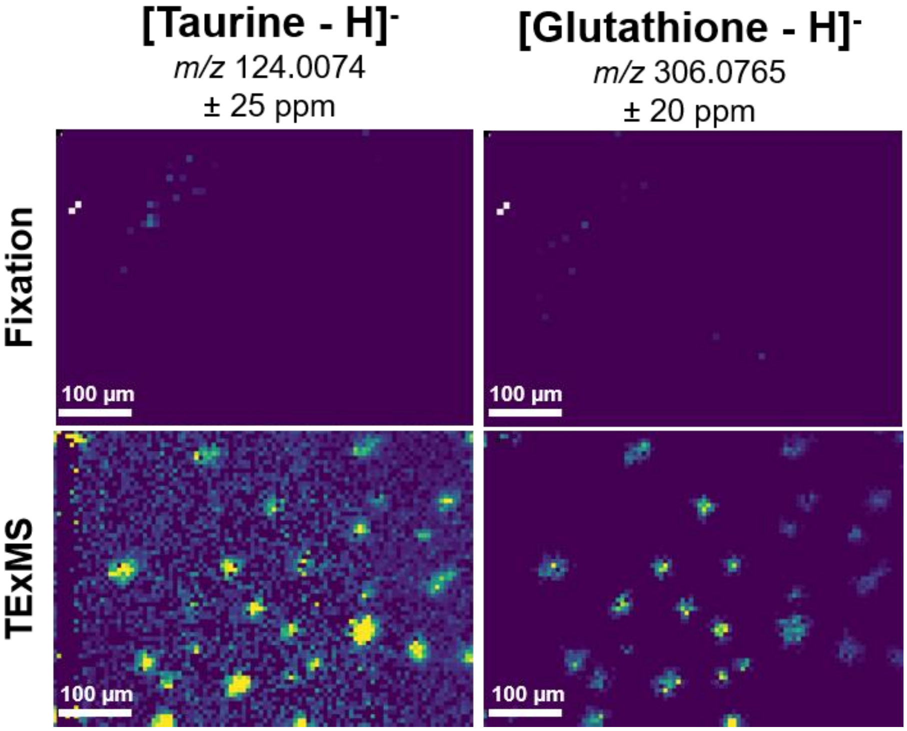


**Figure S10**. Fixation-free tensile expansion supports retention and spatial detection of metabolite associated signals by MALDI-MSI. Representative negative-ion MALDI mass-spectrometry images of taurine, $[M-H]^-$, m/z 124.0074, and glutathione, $[M-H]^-$, m/z 306.0765, obtained from conventionally fixed OVCAR8 samples and samples processed using fixation-free TExMS. Compared with the fixed samples, the TExMS samples exhibited more prominent and spatially localized metabolite-associated signals, consistent with reduced extraction or redistribution of low-molecular-weight species during fixation and washing. Scale bars: 100 µm.
